# Xinjiang desert microbiomes reveal exceptional taxonomic novelty and functional diversity

**DOI:** 10.64898/2026.12.16.774411

**Authors:** Jianwei Chen, Zhengming Zhu, Zhidong Zhang, Tianying Chen, Jiarui Yu, Ruitong Ding, Qiong Jia, Yujing Liu, Ying Sun, Di Wang, Feng Wang, Yu Chen, Yifeng Wang, Youli Bi, Jing Zhu, Chunming Zhou, Ling Peng, Liping Zhan, Xiaohuan Jing, Haixin Chen, Liying Zhu, Guangyi Fan, Karsten Kristiansen, Simon Ming-Yuen Lee, He Huang, Ling Jiang

## Abstract

Deserts microbiomes sustain nutrient cycling and ecosystem functioning under extreme conditions, yet their genomic diversity and biochemical potential remain poorly characterized. Here we present the XDesert catalog, comprising 9,025 species-level genomes reconstructed from 259 soil metagenomes across five geographically isolated desert regions from northern to southern Xinjiang. XDesert spanned 50 phyla, and 98.38% lacked species-level assignments. Regionally distinct communities harbored shared defense capacities, whereas resistance profiles differed among regions, CRISPR-Cas prevalence varied among phyla, and DNA-repair repertoires remained relatively consistent across regions. Six canonical Fe/Mn-SODs and five putative miniature SOD-like proteins lacking two canonical metal-coordinating histidines yielded recombinant preparations that inhibited WST-8 reduction. We further identified 33,233 biosynthetic gene clusters and prioritized clusters from the uncultivated acidobacterial family UBA5704 as antifungal candidates, and RiPPs as antimicrobial candidates with 35 of 69 synthetic RiPP-derived peptides inhibited bacterial growth. This study substantially expands the known biodiversity and taxonomic novelty of desert microbiomes and provides an extensive reservoir for investigating stress responses and discovering bioactive molecules.

**Highlights:**

- Over 98% of the 9,025 genomes from five Xinjiang deserts represent novel species.
- Distinct desert communities share defense functions with regional and taxonomic variation.
- Canonical SOD and putative MiniSOD preparations show superoxide-scavenging activity.
- UBA5704 BGCs show antifungal potential and RiPPs-derived peptides inhibit bacteria.

## Introduction

Deserts occupy nearly one-third of Earth’s land surface, and increasing aridity and land degradation threaten their ecosystem functions^1,2^. Water limitation, intense solar radiation, temperature fluctuations, salinity, and nutrient scarcity constrains biological activity in these environment^3,4^. Where plants and animals are sparse, microorganisms contribute to primary production, nutrient cycling, mineral weathering, and soil formation^5–9^. Changes in desert microbial communities may therefore affect ecosystem functioning across extensive terrestrial areas^10,11^. Their persistence under these conditions also makes desert microbiomes a source of candidate stress-response enzymes and bioactive metabolites^12–15^.

Amplicon, cultivation, and metagenomic studies have documented microbial diversity in hot, cold, saline, and hyperarid deserts^3,8,16,17^. Across drylands, aridity is associated with changes in diversity, biogeochemical activity, and community assembly^18,19^. Actinomycetota, Pseudomonadota (formerly Proteobacteria), and Chloroflexota are prominent desert lineages^20–22^, and genomic studies have identified capacities for resource acquisition, DNA repair, antioxidant defense, osmotic stress responses, and dormancy^23–25^. However, desert microbial genomic resources remain limited^13,26,27^. Many studies often examined individual deserts, or used cultivation, marker genes, and datasets generated with different sampling and analytical procedures^13,18,20^. Recent global surveys have begun to identify shared desert microbial strategies^28^, but dense regional sampling is still needed to resolve species-level diversity and the partitioning of functional repertoires among neighboring desert ecosystems. Furthermore, the genetic diversity of desert microbiomes offers opportunities for enzyme and peptide discovery, but linking genomic predictions to experimentally verified biochemical properties remains a major challenge.

The Xinjiang Uygur Autonomous Region, located in the arid core of Central Asia, offers a natural regional setting for examining these questions. Its “three mountains segmenting two basins” topography comprises the Altai, Tianshan, and Kunlun Mountains ranges surrounding the Junggar and Tarim basins, with mountain barriers that and may restrict microbial dispersal^29,30^. The temperate Junggar desert, hyperarid Turpan-Hami and Taklimakan deserts, saline Lop Nur playa, and cold, high-elevation Pamir desert span more than 5,000 m in elevation and an order of magnitude in aridity^31–33^. They also differ in temperature, salinity, precipitation, potential evapotranspiration (PET), and solar radiation^31,34,35^. Previous surveys have linked Xinjiang desert microbial composition to salinity and aridity, and recovered previously undescribed taxa and bioactive strains^13,35–39^. Yet the extent of species turnover among these regions, and whether it is accompanied by differences in defense and biosynthetic potentials, remain unresolved.

Here, we present the Xinjiang Desert Microbial Genome (XDesert) catalog, comprising representative metagenome-assembled genomes (MAGs) for 9,025 species-level genome bins (SGBs) reconstructed from 20.68 Tb of metagenomic sequence data obtained from 259 soil samples across five geographically isolated desert regions. We assessed species-level novelty and regional community structure, and further examined antibiotic and metal resistomes, CRISPR-Cas systems, DNA repair, antioxidant defense, and secondary-metabolite biosynthetic gene clusters (BGCs) to distinguish broadly distributed capacities from regional and taxonomic differences. We further used BGC-based bioactivity predictions to prioritize the acidobacterial family UBA5704 as a source of candidate antifungal metabolites, and complemented genome mining with recombinant superoxide dismutase (SOD) assays and antibacterial screening of synthetic RiPP-derived peptides. Thus, our study establishes a species-resolved resource for investigating how desert microbial diversity is partitioned across regions and for prioritizing genetic candidates for functional characterization.

## Results

### Desert ecosystems harbor extraordinary microbial diversity and novelty

We collected 259 topsoil samples for metagenomic sequencing from five desert regions spanning northern to southern Xinjiang Uygur Autonomous Region, northwestern China (**Figure 1A** and **Table S1**). These sites reflect Xinjiang’s distinctive topography and encompass a broad spectrum of desert ecosystems, including the temperate arid deserts of the Junggar Basin (n = 89), the hyperarid deserts of the Turpan-Hami Basin (n = 102), the cold, high-elevation deserts of the Pamir Plateau (n = 22), the hyperarid sand sea of the Taklamakan Desert (n = 39) and the adjacent radioactively contaminated Lop Nur playa (n = 7). Together, these sites spanned an elevational range of nearly 5,000 m (**Figure S1A**) and differed by an order of magnitude in aridity (**Figure S1B**). They also differed in mean temperature, PET, and solar radiation (**Figure S1C-E**). Deep shotgun metagenomic sequencing generated 20.68 Tb of sequence data, with an average of 79.86 Gb per sample (**Table S1**). By combining individual- and multiple-sample binning strategies, we recovered a total of 14,205 MAGs ranging from medium to near-complete quality. Dereplication at 95% average nucleotide identity (ANI) yielded 9,025 SGBs, which constitute the XDesert catalog and represent a region shaped by strong continentality and by contrasting extremes of aridity, temperature, and elevation (**Table S2**).

**Figure 1.**
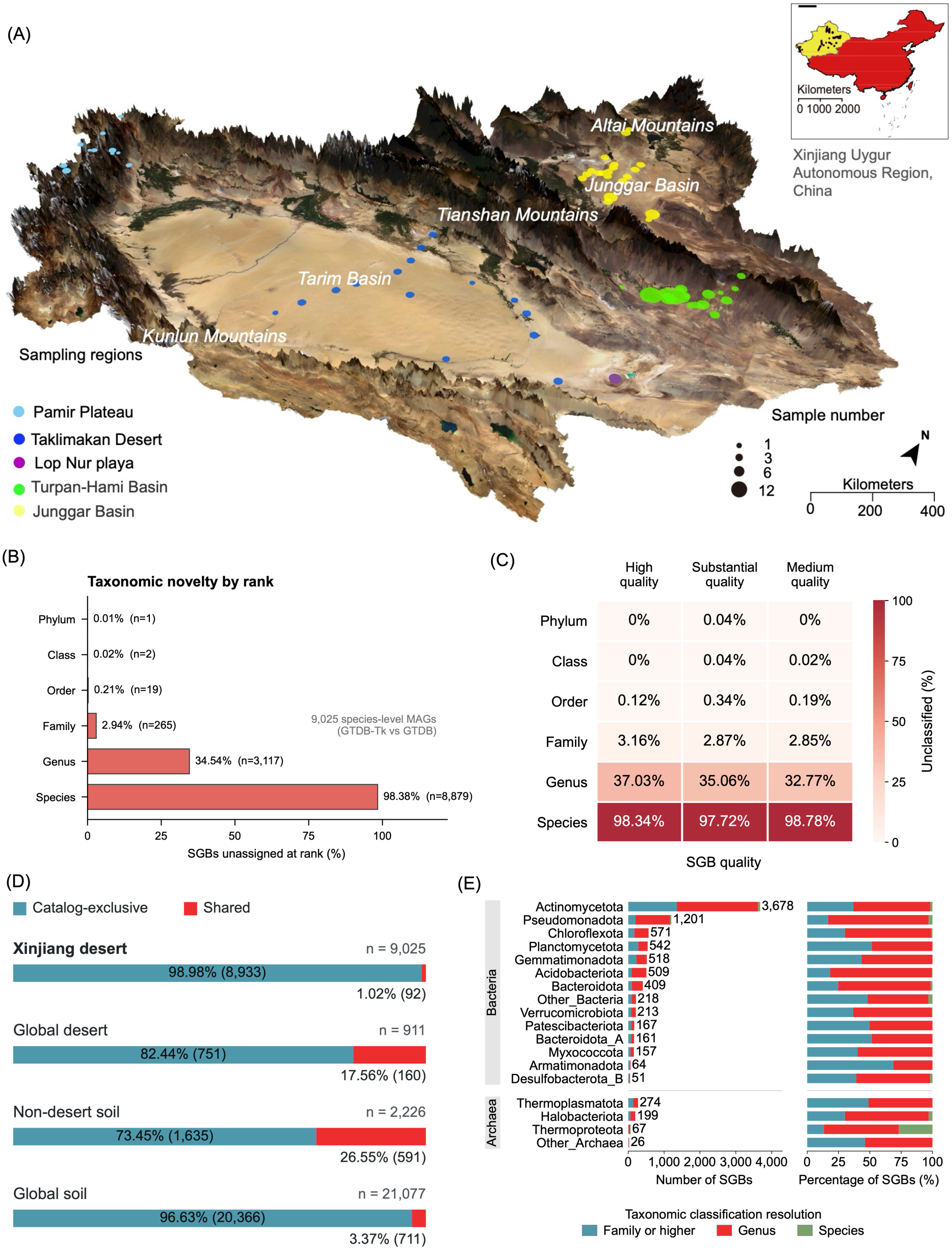
Taxonomic novelty and regional distribution of the Xinjiang Desert genome catalog. **(A)** Soil sampling sites in the five desert regions: Junggar, Turpan-Hami, Taklimakan, Lop Nur, and Pamir. Colors indicate region; point size indicates the number of samples at each coordinate. **(B)** Taxonomic assignments of the 9,025 non-redundant SGBs, determined with GTDB-Tk against the GTDB reference database (v220). Bars show the percentages and counts of SGBs unassigned at each rank. **(C)** The percentages of SGBs unclassified at six taxonomic ranks, from phylum to species, in the near-complete, substantial-, and medium-quality strata defined in Methods. **(D)** Overlap between the Xinjiang desert catalog and three public genome catalogs. Stacked bars show the proportions of entries in the Xinjiang desert, global desert, non-desert soil, and global soil lists whose representative identifiers are unique to that list or also occur in at least one of the other three lists. Shared entries are counted once per input occurrence regardless of the number of other catalogs containing the identifier. **(E)** Taxonomic classification resolution across bacterial and archaeal phyla. Stacked bars show SGB counts (left) and within-group percentages (right) for three mutually exclusive GTDB classification-resolution categories: family or higher, with neither genus nor species assigned; genus, with genus assigned but species unassigned; and species, with all rank assigned. Sixteen phyla are displayed individually, and the remaining bacterial and archaeal SGBs are pooled separately as Other_Bacteria and Other_Archaea. See also Figures S1and S2, and Tables S1-S2.

The catalog comprised 2,471 (27.38%) near-complete representative genomes with completeness ≥90%, contamination ≤5%, and quality score (QS) ≥50%, and additional representatives with 2,373 (26.29%) substantial-quality, and 4,181 (46.33%) medium-quality genomes (see Methods). Genome size, GC content, N50, completeness, and contamination showed comparable distributions across the five regions (**Figure S2A,B** and **Table S2)**. Surprisingly, taxonomic assignment against the Genome Taxonomy Database (GTDB, v220) revealed extensive novelty throughout the catalog. Of the 9,025 representative SGBs, 8,879 (98.38%) lacked a species-level assignment and were considered putatively novel species, including 3,117 (34.54%) unassigned at the genus level and 265 (2.94%) unassigned at the family level or above (**Figure 1B**). The proportion unclassified at the species level remained consistently high across the near-complete, substantial-, and remaining medium-quality SGBs (98.34%, 97.72%, and 98.78%, respectively) (**Figure 1C** and **Table S2)**. At the genus level, the corresponding proportions were 37.03%, 35.06%, and 32.77%, showing no increase with decreasing genome quality. These patterns indicate that the extensive taxonomic novelty was retained among near-complete genomes and was not solely attributable to genomic incompleteness. The proportion of novel species was notably higher than that reported for other environmental catalogs, including publicly available desert soils (51.4% and 82.27%)^13,39^, global soil (SMAG catalog, 78.43%)^14^, and the deepest hadal sediments on Earth (MEER catalog, 89.42%)^40^. Moreover, joint clustering at 95% ANI with the global desert and non-desert soil MAG collections^28^ revealed minimal species-level overlap with 92 of the XDesert SGBs being shared with the three public datasets, and only 37 being shared with the global desert dataset (**Figure 1D**). Thus, XDesert catalog substantially expands the species-level genomic diversity represented in these published collections rather than primarily recovering previously cataloged species.

In total, the 9,025 SGBs comprising 8,459 bacterial and 566 archaeal genomes spanned 50 bacterial and archaeal phyla, and the unassigned genomes were distributed across both prokaryotic domains and all well-represented phyla rather than being concentrated in a single clade (**Figure 1E** and **Figure S2C,D**). Actinomycetota contributed the most genomes (3,678 SGBs), followed by Pseudomonadota (1,201) and Chloroflexota (571). Across all phyla, a large proportion of SGBs remained unclassified at the species level, ranging from 73.13% in Thermoproteota to even 100% in Planctomycetota, Myxococcota, Thermoplasmatota, and three other phyla, highlighting extensive taxonomic novelty (**Figure 1E**)^26,41^. Genus-level taxonomic resolution also varied markedly among phyla. In Pseudomonadota and Acidobacteriota, 80.10% and 81.34% of the SGBs, respectively, were assigned to known genera but remained unclassified at the species level, suggesting that their novelty predominantly resides within established genera. In contrast, substantial proportions of SGBs in Planctomycetota (51.66%), Bacteroidota_A (51.55%), Patescibacteriota (49.70%), and Thermoplasmatota (48.91%) remained unclassified at the genus level, suggesting a higher prevalence of novel higher-rank lineages in Xinjiang desert ecosystems.

Although the regions shared major phyla, genome recovery at the species level was largely region-specific. Of the 9,025 SGBs, 8,898 (98.59%) were recovered from only one desert region, whereas 127 (1.41%) were recovered from multiple regions and none from all five (**Figure S2E**). Mapping-based detection increased the proportion of genomes shared among regions to 22.29% (2,012 SGBs), including only 10 (0.11%) detected in all five regions, whereas 77.71% (7,013 SGBs) remained detectable in only one region (**Figure S2F**). For example, 4,285 of the 5,953 SGBs detected in Junggar and 871 of the 1,471 detected in Taklimakan were detected only in the respective region. Species novelty exceeded 95% in every region, highlighting widespread microbial novelty throughout Xinjiang desert ecosystems, whereas phylogenetic analysis revealed no clear separation of deep lineages among regions despite their distinct species compositions **(Figure S2C,D)**.

### Community composition and inferred associations differ among desert regions

We found that the five desert regions differed not only in species detection but also in microbial community composition (**Figure 2A**). Genome-based abundance profiles revealed that Actinomycetota dominated four regions (47.37-72.66%), peaking in Lop Nur, whereas Pseudomonadota predominated in Taklimakan (31.82%), exceeding the relative abundance of Actinomycetota (26.30%). Pseudomonadota accounted for only 7.11-15.86% of the community in the other four regions. Other major phyla showed distinct regional patterns. For example, the relative abundance of Halobacteriota ranged from 0.31% in Pamir to 16.16% in Turpan-Hami, and Acidobacteriota was more abundant in Pamir (7.93%) and Junggar (6.35%) than in the other regions (0.36-0.81%). Among all sequenced samples, the Junggar Basin and Pamir Plateau, which received more precipitation, had the most similar profiles, whereas the hyperarid Turpan-Hami, Taklimakan, and Lop Nur communities had distinct compositions (**Figure S3A**). An independent read-reference-based profile reproduced these broad compositional patterns (**Figure S3B**). Shannon diversity varied among regions, with the highest values in the Junggar and the Pamir, intermediate values in Taklimakan and Lop Nur, and the lowest values in Turpan-Hami (**Figure 2B**). To determine whether regional taxonomic differentiation was accompanied by comparable functional divergence, we compared community profiles at the phylum, family, SGB and KO levels. Principal Coordinates Analysis (PCoA) based on the Bray-Curtis dissimilarity of SGB composition separated samples by region (PERMANOVA, R^2^ = 0.197, P = 0.001; **Figure 2C**). Junggar and Pamir samples overlapped most closely, whereas Taklimakan formed a compact group, and Turpan-Hami and Lop Nur occupied distinct regions of the ordination space. Regional structure was also evident in phylum, family, and KO profiles (PERMANOVA, R^2^ = 0.243, 0.258, and 0.217, respectively; all P = 0.001), indicating that geographic differentiation extended across taxonomic levels and functional profiles (**Figure 2D** and **Figure S3C,D**).

**Figure 2.**
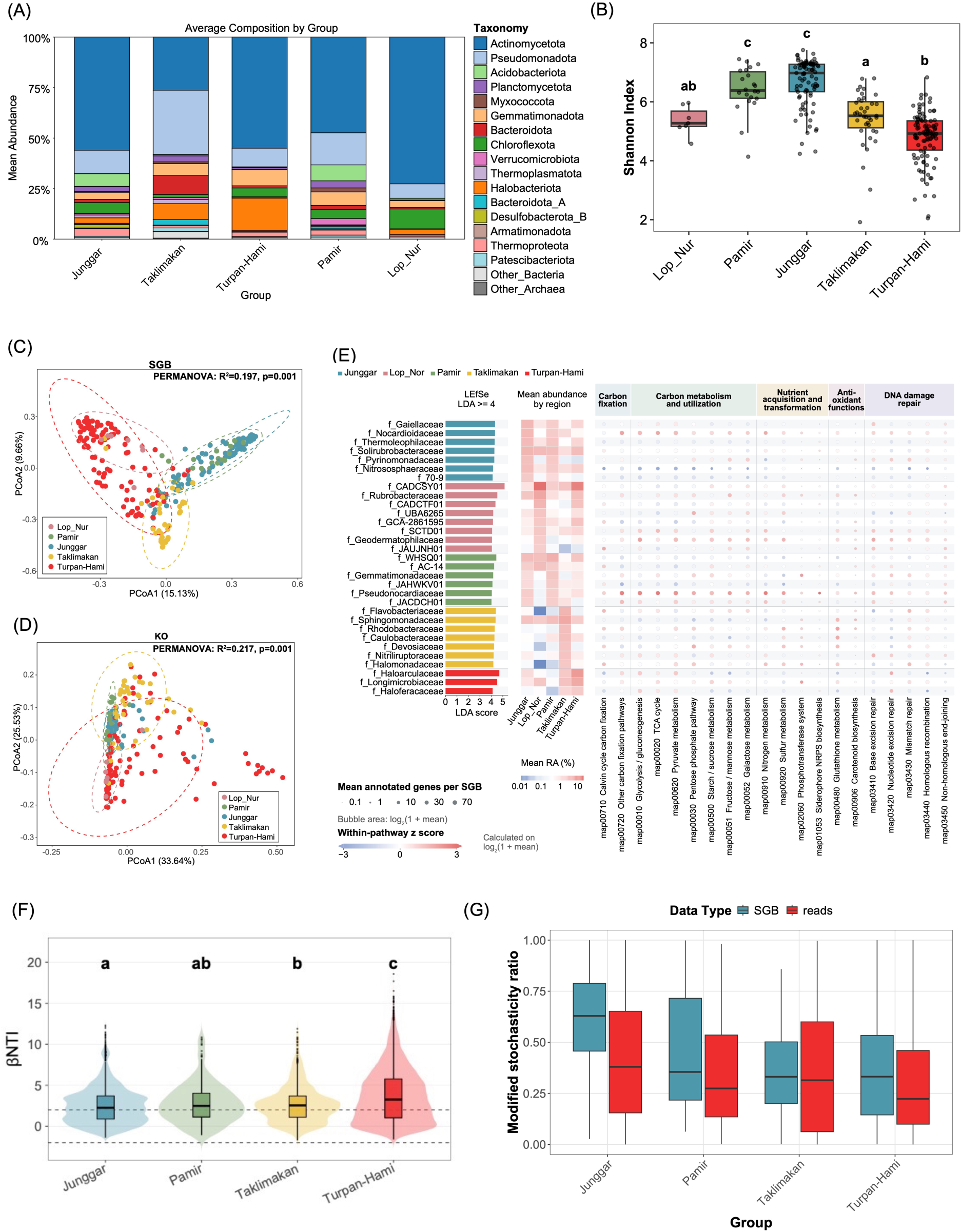
Regional differences in community composition, diversity, and assembly processes. **(A)** Mean phylum-level relative abundance across samples from each desert region. Colors indicate GTDB phyla; low-abundance phyla are grouped as Others. **(B)** Shannon diversity of SGB abundance profiles (n = 259 samples: Junggar, n = 89; Taklimakan, n = 39; Turpan-Hami, n = 102; Pamir, n = 22; Lop Nur, n = 7). Boxes show medians and interquartile ranges. Whiskers extend to values within 1.5 times the interquartile range, and points represent samples. Letters indicate pairwise Wilcoxon comparisons with Benjamini-Hochberg correction; regions sharing a letter do not differ significantly. **(C and D)** Principal coordinate analysis (PCoA) of Bray-Curtis dissimilarity based on SGB abundance (**C**) and KO abundance (**D**) profiles. Points represent samples, colors indicate regions, and ellipses summarize group dispersion. **(E)** Regional family associations and annotated metabolic potential. Left, the 31 discriminant families identified by combining pairwise MaAsLin2 comparisons (q < 0.05) with LEfSe (LDA score ≥ 4). Families are grouped by region and ordered by decreasing LDA score within each group. Middle, heatmap of regional mean relative abundance. Right, mean numbers of annotated genes per SGB for 20 KEGG pathways, grouped into carbon fixation, carbon metabolism and utilization, nutrient acquisition and transformation, antioxidant-related functions, and DNA damage repair. **(F)** Beta-nearest taxon index (βNTI) by region. Violin and box plots show the distributions; dashed lines mark βNTI = +2 or −2. Distributions were compared using the Kruskal-Wallis test (χ^2^ = 291.45, df = 4, P < 0.001). Letters indicate pairwise Wilcoxon comparisons with Benjamini-Hochberg correction. **(G)** Modified stochasticity ratio (MST) by region and data type. Box plots show the distributions, and the dashed line marks the reference value MST = 0.5. See also Figures S3 and S4.

To identify taxonomic biomarkers underlying this regional differentiation, we combined pairwise MaAsLin2 comparisons (q < 0.05) with LEfSe analysis (LDA score ≥ 4), identifying 31 families that distinguished microbial communities among the desert regions (**Figure 2E**). These comprised 28 bacterial families (including 18 Actinomycetota and five Pseudomonadota families) and three archaeal families. Genome-resolved profiling revealed differences among these families in the mean gene counts annotated to carbon metabolism, nutrient acquisition and transformation, antioxidant-associated metabolism, and DNA damage repair (**Figure 2E**). Gaiellaceae, Nocardioidaceae, Sphingomonadaceae, and Flavobacteriaceae encoded larger mean gene counts annotated to heterotrophic carbon utilization^42–45^, whereas Nitrososphaeraceae and Longimicrobiaceae contributed to previously reported ammonia-oxidation potential^46^, and adaptation to nutrient limitation^47^, respectively. Glutathione metabolism, carotenoid biosynthesis, and multiple repair pathways occurred across numerous families, with lineage-dependent gene counts^48–50^. These profiles distinguish the measured annotations from broader stress-tolerance traits described for individual lineages, and motivate a catalog-wide examination of specific defense and maintenance systems.

We next examined environmental associations and community assembly patterns. Microbial diversity ordering tracked major environmental contrasts, with higher diversity in the comparatively moist Junggar and Pamir regions and lower in the hot, strongly evaporative Turpan-Hami Basin (**Figure S1A-E**). Distance-based redundancy analysis (db-RDA) revealed that the five environmental variables together explained 16.3% of community variation in constrained ordination, with precipitation and PET showing the strongest associations with turnover (**Figure S3E**). Moreover, median β-nearest taxon index (βNTI) values were >2 across the four desert regions included in the analysis, consistent with heterogeneous selection under the null-model framework, with the strongest signal observed in Turpan-Hami (**Figure 2F**). Consistently, modified stochasticity ratio (MST) values calculated from both genome- and read-reference-based abundance profiles were below 0.5 in nearly all regions, supporting a predominant role for niche-based selection in community assembly (**Figure 2G**).

Beyond taxonomic composition, co-occurrence network topology also revealed pronounced regional differences in the organization of inferred microbial associations (**Figure S4A**). Taklimakan exhibited a higher mean degree (91.6), indicating more extensive associations among taxa, together with the highest betweenness centralization (0.13), suggesting a more uneven concentration of bridging roles among network members. In contrast, Turpan-Hami combined a relatively low mean degree (18.8) with the highest clustering coefficient (0.70), indicating tightly interconnected local neighborhoods despite fewer associations per taxon overall. Although Junggar exhibited the second-highest number of nodes, it had the second-fewest edges (29,052), the lowest mean degree (12.0), and the longest average path length (8.45), revealing a comparatively large but sparsely connected association network. In addition, we identified 116, 18, 215, and 135 network hub SGBs in the Junggar, Turpan-Hami, Pamir, and Taklimakan networks, respectively (**Figure S4B**). Hub SGBs differed markedly among regions in number, taxonomic composition and abundance, reflecting regional specificity in their inferred network roles (**Figure S4B,C**).

### Characterization of antibiotic and metal resistomes

Although antibiotic-resistance genes (ARGs) and metal/metalloid-resistance genes (MRGs) have been documented in desert microbiomes, their distribution across geographically isolated desert communities and microbial lineages remains poorly resolved^25,51–53^. We used XDesert catalog to distinguish resistance categories shared across regions from differences in their representation and taxonomic hosts. Overall, we identified 5,841 SGBs harboring ARGs, MRGs, or both (**Figure 3A**). ARGs were detected in 5,789 SGBs (64.14%), MRGs in only 272 SGBs (3.01%), and both classes in 220 (2.44%). Genes annotated as conferring glycopeptide resistance, including *van*-type determinants, predominated in all five regions, being detected in 56.77%, 50.16%, 43.05%, 62.20%, and 54.95% of the SGBs recovered from Junggar, Turpan-Hami, Taklimakan, Lop Nur, and Pamir, respectively (**Figure 3B**). Taklimakan had the highest proportions of MAGs with resistance annotations for tetracyclines, fluoroquinolones, disinfectants and antiseptics, phenicols, and diaminopyrimidines, whereas Junggar had the highest proportion for rifamycins. MRGs were detected less frequently but also exhibited regionally uneven distributions. Copper-, iron-, and zinc-resistance genes were the most prevalent, occurring in 120, 62, and 34 SGBs, respectively (**Figure 3C**). Specifically, Taklimakan had the highest overall MRG carrier proportion and contributed 18 of the 31 chromium-associated carriers, 12 of the 29 arsenic-associated carriers, 12 of the 18 selenium-associated carriers, and 10 of the 12 tellurium-associated carriers, indicating a distinctive contribution of resistance to oxyanion-forming elements (**Figure 3C**). Consistent with these regional differences in carrier proportions, both ARG and MRG profiles exhibited significant regional structure (PERMANOVA, R^2^ = 0.226 and 0.294, respectively; both P = 0.001), showing regional differentiation in resistance-profile composition despite the occurrence of resistance-profile composition (**Figure 3D,E**).

**Figure 3.**
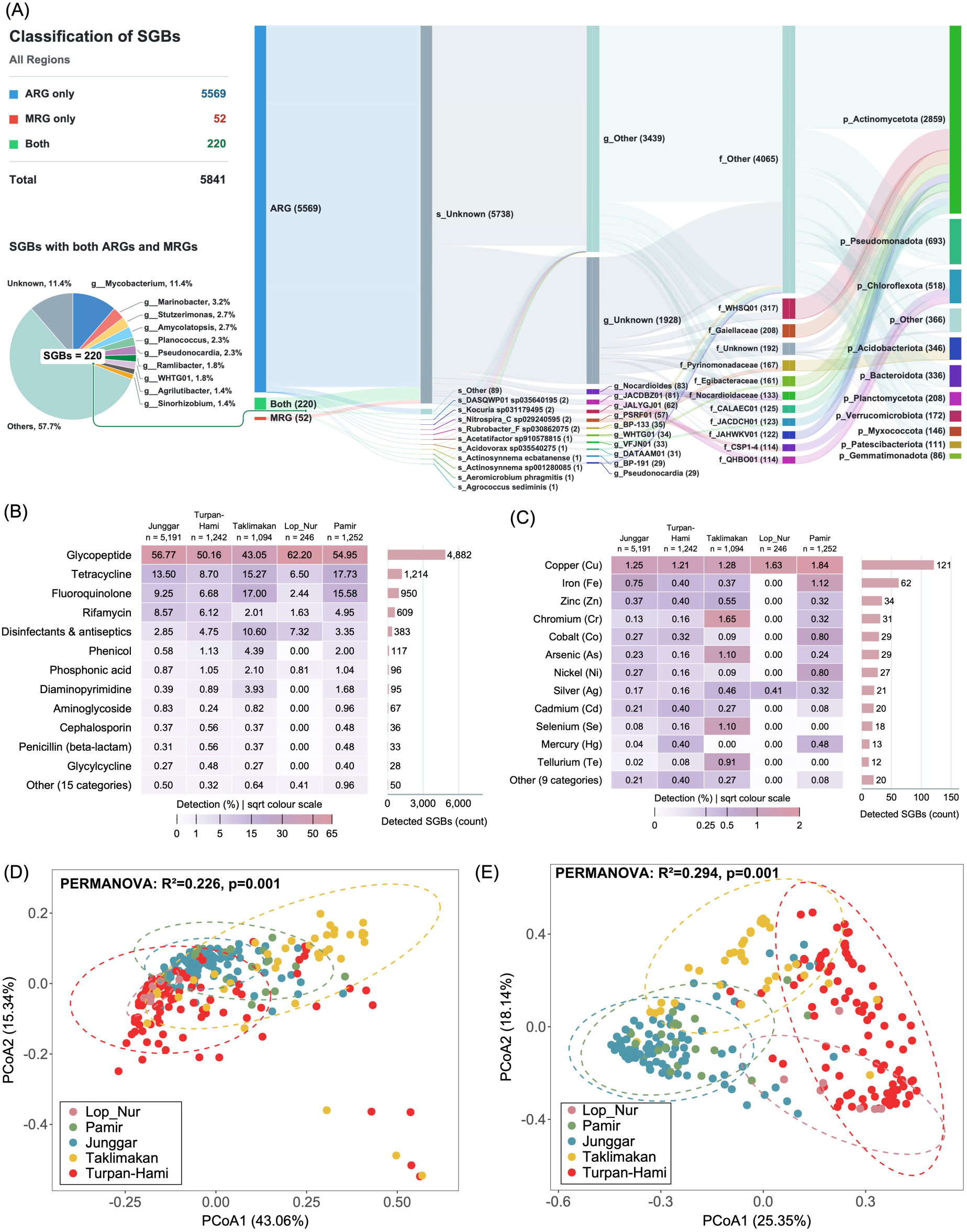
Regional and taxonomic distributions of ARGs and MRGs. **(A)** Taxonomy of 5,840 resistance-carrying SGBs. The Sankey diagram links resistance category (ARG only, n = 5,569; MRG only, n = 51; both ARG and MRG, n = 220) to GTDB taxonomic ranks. Ribbon colors indicate resistance category. The pie chart shows the genus-level composition of the 220 SGBs carrying both ARGs and MRGs. **(B)** ARG detection by antibiotic drug class and region. The 12 most prevalent classes are shown individually; the remaining classes are pooled as Other. Heatmap showing the percentage of SGBs from each desert region with at least one annotation assigned to each ARG-associated category. Adjacent bars show detected SGBs. **(C)** MRG detection by target metal or metalloid and region, displayed as in (**B**). The most prevalent targets are shown individually; the remaining targets are pooled as Other. Heatmap showing the percentage of SGBs from each desert region carrying at least one corresponding MRG annotation. Adjacent bars show detected SGBs. (**D and E**) PCoA of Bray-Curtis dissimilarity based on ARG abundance (**D**) and MRG abundance (**E**) profiles. See also Figures S5-S7.

We next examined the taxonomic contributors to these resistance classes. Actinomycetota accounted for the largest number of resistance-carrying SGBs (2,859 of 5,840), followed by Pseudomonadota (693) and Chloroflexota (518) (**Figure 3A**). Within each phylum, carrier proportions differed by resistance class. Glycopeptide-resistance annotations were more frequent in Actinomycetota and Chloroflexota, whereas fluoroquinolone- and tetracycline-resistance annotations were more frequent in Pseudomonadota (**Figure S5A**). Pseudomonadota also had higher proportions of SGBs carrying copper- and zinc-associated resistance annotations than Actinomycetota (**Figure S5A**). In addition, ARG-MRG co-carriage occurred in all five regions and involved 80.88% (220/272) of MRG-positive SGBs. Actinomycetota and Pseudomonadota each accounted for 39.09% of co-carriers, with *Mycobacterium* accounting for 11.36% of the total (**Figure 3A**). Burkholderiaceae, Mycobacteriaceae, and Pseudonocardiaceae hosted combinations spanning multiple ARG and MRG classes (**Figure S5B**). Nevertheless, the taxonomic composition of ARG-MRG co-carriers varied among regions (**Figure S5C**). Actinomycetota predominated in Junggar, Pamir, and Turpan-Hami (accounting for 44.74%, 52.50%, and 52.63%, respectively), whereas Pseudomonadota dominated in Taklimakan (60.00%). Notably, Taklimakan had the largest proportion of co-carrier SGBs (45/1,094; 4.11%) and included six *Stutzerimonas* and three *Halopseudomonas* co-carrier SGBs. Neither genus was represented among co-carriers from the other regions examined (**Figure S5C** and **Table S2**). These findings show that resistance categories shared across desert regions were carried by different host assemblages.

### CRISPR-Cas systems vary across regions and phyla

CRISPR-Cas systems provide sequence-specific defense against phages and other invading genetic elements and therefore influence the balance between defense and genetic innovation, shaping microbial survival and adaptation under harsh environmental conditions^54–56^. We excluded Lop Nur which had the smallest sample size. In our catalog, Cas operons were detected in 8.76% of SGBs (791/9,025), compared with 6.04-9.64% in permafrost and soil catalogs^14,57,58^ (**Figure S6A**). Detection rates ranged from 7.42% in Junggar to 14.25% in Turpan-Hami, with intermediate values in Pamir (9.19%) and Taklimakan (9.78%). CRISPR array detection rates also varied among regions, ranging from 9.60% to 17.55% (**Figure S6B**). Turpan-Hami had the highest Cas-protein and spacer densities (0.30 proteins and 0.95 spacers per Mb, respectively), whereas Pamir had a higher spacer density than Taklimakan despite its lower Cas-protein density (**Figure S6C**). Cas operon prevalence also differed among microbial. Among the 16 major phyla represented by at least 50 SGBs, Cas operon detection was highest in Planctomycetota (31.00%), Myxococcota (28.66%), and Verrucomicrobiota (25.82%), compared with 3.32% in the largest phylum Actinomycetota and no detected operons in Patescibacteriota (**Figure S6D**). Cas-protein and spacer densities also varied markedly among phyla, with mean Cas-protein density peaking in Bacteroidota_A (0.52 per Mb), whereas mean spacer density peaked in Thermoplasmatota (**Figure S6E**).

### DNA repair repertoires show limited regional variation and lineage-dependent scaling

The 9,025 SGBs encoded a shared core of near-universal DNA-repair orthologs (88 KOs), together with a smaller set of accessory genes (39 KOs) (**Figure S7A**). The latter varied substantially among phyla but showed no clear regional pattern, providing a genomic basis for examining repair repertoires relevant to desiccation, and radiation-associated damage^23,24^. To assess DNA-repair potential relative to genome coding capacity, we fitted a power-law relationship between estimated total protein counts and DNA-repair protein counts across the entire catalog after correction for genome quality. The number of unique genes encoding DNA-repair proteins increased with the estimated total protein count, indicating that larger genomes contained more genes encoding DNA-repair proteins, but these proteins represented a smaller fraction of the total proteins (R^2^ = 0.3320; **Figure S7B**). Residual distributions did not differ significantly among the five regions, indicating limited regional departure from this scaling relationship. They did, however, differ between the two domains. Archaea exhibited significantly negative residuals, indicating that archaeal MAGs contained fewer genes encoding repair proteins overall than bacterial MAGs (median 45.83 versus 84.81 per MAG). Consistent with this domain-level pattern, individual phyla exhibited significantly positive or negative residuals, indicating taxon-associated differences that are not fully captured by total protein counts.

Estimated DNA-repair protein counts differed significantly among regions, but the differences were modest (P < 0.001), with estimated repair-protein counts increasing from 80.20 per MAG in Turpan-Hami to 85.87 in Pamir (**Figure S7C**). In contrast, DNA-repair protein counts varied more widely among phyla, with estimated means ranging from 36.77 to 115.25 per MAG (P < 0.001; **Figure S7D**). Mean DNA-repair protein counts were highest in Myxococcota (115.25 per MAG), followed by Gemmatimonadota (98.22) and Acidobacteriota (98.05), and lowest in the archaeal phyla Halobacteriota (51.15), Thermoplasmatota (46.24), and Thermoproteota (36.77), which also showed the most negative mean residuals (−0.19, −0.20 and −0.30, respectively) from the overall scaling relationship. These differences extended across individual categories, with Myxococcota exhibiting the highest mean counts of double-strand break repair (DSBR) (41.67), single-strand break repair (SSBR) (50.83), translesion synthesis (TLS) (10.72), and other repair proteins (12.04). In contrast, the three archaeal phyla exhibited mean counts of 15.35-18.87 for DSBR, 14.65-24.39 for SSBR, 1.05-1.69 for TLS, and 5.16-8.67 for other repair proteins.

Although Patescibacteriota encoded the fewest DNA-repair proteins on average among bacterial phyla (77.29 per MAG), it exhibited the highest mean positive residual (0.12) from the overall scaling relationship (P < 0.001; **Figure S7E**). Despite their characteristically compact genomes^59^, these results indicate that Patescibacteriota encoded more repair proteins than expected from their total protein counts, indicating retention of repair-related coding potential relative to genome coding capacity. The modest regional differences and lack of regional shifts in scaling residuals contrast with the lineage-associated variation in DNA repair-gene counts.

### Superoxide dismutase genes are widespread across regions and lineages

Beyond the antioxidant-associated pathways identified in the family-level profiles, we examined SODs as a specific component of oxidative-stress defense relevant to desert conditions^60,61^. A total of 12,854 SOD genes were detected in 7,753 of the 9,025 XDesert SGBs, including 7,193 Fe/Mn SODs (55.96%), 3,953 Cu/Zn SODs (30.75%), and 1,708 Ni SODs (13.29%). As observed for DNA repair proteins, SOD genes were detected across bacterial and archaeal phyla and in all five desert regions, indicating that the capacity for enzymatic superoxide detoxification is broadly distributed among Xinjiang desert microbiomes (**Figure 4A**). SOD family detection varied among phyla. Cu/Zn SODs were detected in 124 of 157 Myxococcota SGBs (78.98%), whereas Ni SODs were detected in 267 of 571 Chloroflexota SGBs (46.76%) but in none of the 1,201 Pseudomonadota SGBs (**Figure 4A**). By contrast, the proportion of SGBs encoding at least one SOD varied little across the five desert regions, from 85.69% in Junggar to 87.80% in Lop Nur (**Figure 4B**). Fe/Mn SODs were the most frequently detected family in every region (55.7-70.3% of SGBs). Furthermore, SOD-encoding SGBs collectively accounted for significantly higher relative abundances than SGBs without detected SOD genes across the examined phyla, with the largest median differences in Actinomycetota and Pseudomonadota, supporting a widespread role for superoxide detoxification in Xinjiang desert microbiomes (**Figure 4C**).

**Figure 4.**
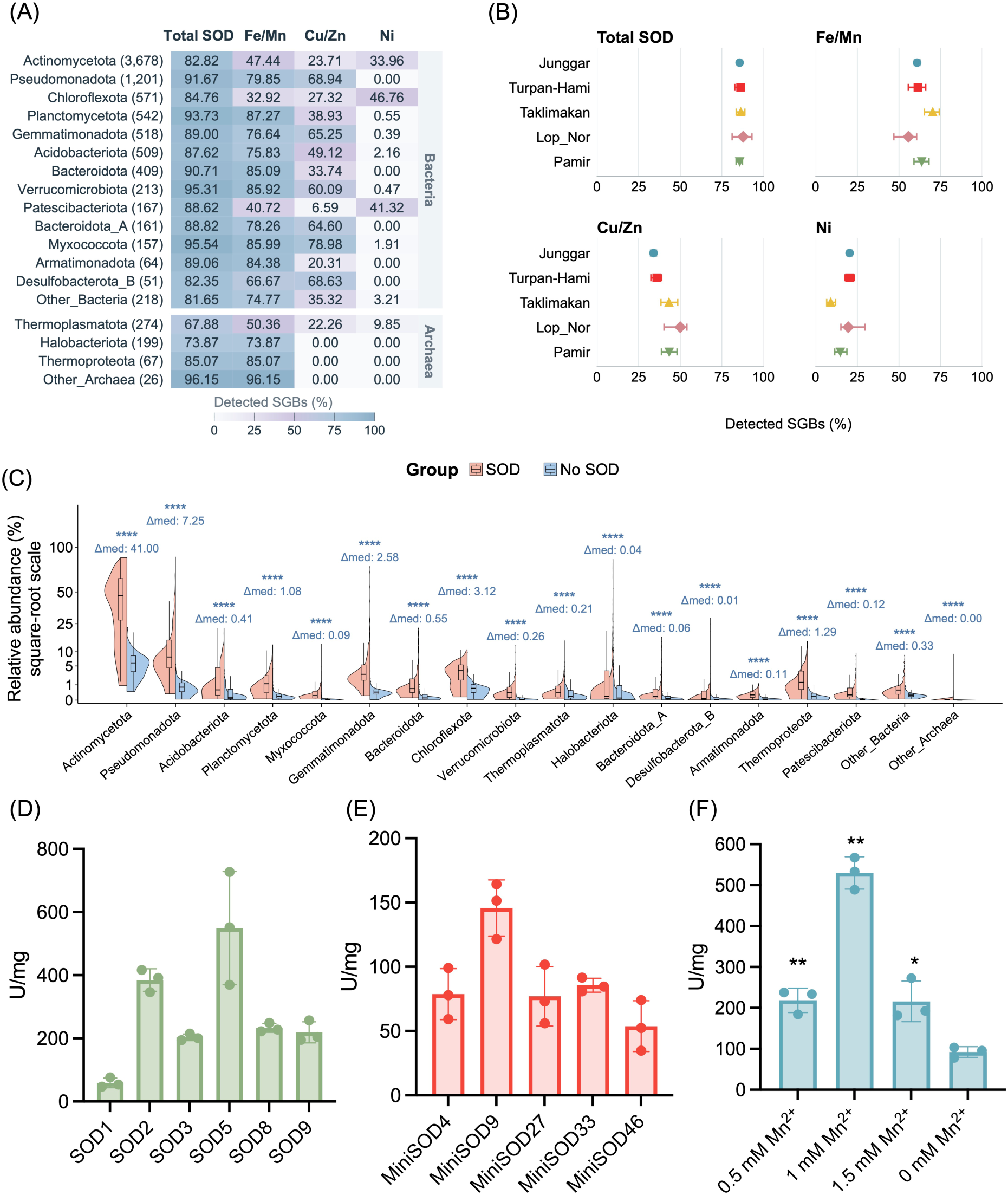
SOD gene distributions and activity of selected full-length SODs and MiniSODs. **(A)** Detection frequencies of Fe/Mn-, Cu/Zn-, and Ni-SOD family annotations across 16 individually displayed phyla, with the remaining bacterial and archaeal phyla pooled separately. Heatmap colors and values show the percentages of all SGBs in each group with the indicated annotation. The first column shows total SOD detection, the percentage of SGBs with at least one SOD-family annotation. **(B)** Regional detection frequencies of total SOD and each SOD family across the five desert regions. In each panel, points indicate the observed percentage of SGBs positive within each region. An SGB is positive if at least one corresponding Pfam family annotation is present; multiple copies are counted once per type. An SGB can carry more than one SOD type, and Total SOD includes any SGB carrying at least one type. Horizontal lines show pointwise 95% percentile intervals from 2,000 bootstrap resamples of whole source groups within each region. **(C)** Relative abundances of SOD-encoding and non-SOD-encoding SGBs across microbial phyla. Violin plots show the distributions of sample-level relative abundances summed across SGBs with detected SOD genes (salmon) or without detected SOD genes (blue) within each phylum. Box plots indicate medians and interquartile ranges. Δmed denotes the difference in median relative abundance between the two groups. Asterisks indicate statistical significance (****P < 0.0001). **(D and E)** Apparent specific activities of full-length SODs **(D)** and MiniSODs **(E)**. Lysate from *E. coli* BL21(DE3) carrying empty pET-22b(+) was prepared and assayed in parallel as a negative control. Bars show the mean of three independent reactions; points show the individual replicates. (**F**) Apparent specific activity of purified MiniSOD9 under different manganese supplementation conditions. Recombinant MiniSOD9 was expressed in *E. coli* with the indicated concentrations of MnCl_2_ added to the culture medium (0, 0.5, 1, or 1.5 mM). MiniSOD9 was purified by gravity-flow nickel-affinity chromatography using stepwise imidazole elution (20, 50, 100, 200, 300, and 500 mM; 3 mL per step), rather than the single 300 mM elution used in the initial screen of five MiniSODs. See also Figure S8 and Tables S3-S4.

To evaluate the enzymatic activity of SODs identified in XDesert catalog, we focused on Fe/Mn SODs, the most abundant class, and select 10 canonical-length candidates (191-207 aa) for gene synthesis and recombinant expression (**Table S3**). Both FeSODs and MnSODs share a conserved two-domain fold and first coordination sphere^62,63^. Canonical Fe/Mn-SODs have a five-coordinate, distorted trigonal-bipyramidal metal center formed by three histidine residues, one aspartate residue, and a solvent molecule. In *E. coli* MnSOD, these protein ligands are His26, His81, Asp167, and His171^61,62^. Of the 10 candidates, six yielded sufficient protein for activity measurements. AlphaFold3 models of all six candidates showed the canonical Fe/Mn SOD fold and the expected arrangement of metal-binding residues (**Figure S8A**). SDS-PAGE revealed marked differences in solubility. SOD2 and SOD9 were prominent in the pellet, whereas SOD5 and SOD8 were readily detected in the supernatant (**Figure S8B**). We assessed superoxide-scavenging activity using a coupled assay in which superoxide generated by xanthine oxidase reduces water-soluble tetrazolium salt 8 (WST-8) to a colored formazan. Inhibition of formazan formation provided a measure of superoxide scavenging. All six preparations inhibited WST-8 reduction, with mean apparent specific activities ranging from 59.1 to 549.3 U/mg. SOD5 exhibited the highest apparent specific activity, comparable to that of our previously characterized SOD from *Deinococcus wulumuqiensis* R12, isolated from Lop Nur^64^ (**Figure 4D** and **Table S4**).

Among the genes annotated as Fe/Mn SODs, 529 encoded proteins of only 50-150 amino acids (aa) that were predicted to be complete, compared with approximately 200 aa for canonical Fe/Mn SOD subunits. Genomic context and BLASTX analyses identified 500 putative short SOD-like ORFs, of which 295 (59.0%) were located within 100 bp of a contig end. After excluding 26 ORFs located within 3 bp of contig ends, 344 of the remaining 474 sequences (72.6%) aligned predominantly to the C-terminal regions of canonical Fe/Mn-SODs, suggesting that many may represent N-terminally truncated proteins resulting from incomplete metagenomic assembly. Despite their reduced lengths, 345 of the 474 sequences (72.8%) retained four conserved residues (Pro, Asp, His and Trp) characteristic of Fe/Mn-SODs. We provisionally designated short proteins retaining these residues as putative miniature SOD-like proteins (MiniSODs). Given that truncated enzymes can retain catalytic activity^65–67^, we selected 41 candidates of 50-132 aa based on the predicted solubility for gene synthesis and expression, and five yielded sufficient soluble protein for activity measurements (**Table S3**). All five sequences retained the C-terminal DVWEH motif but lacked the residues corresponding to the two N-terminal histidines that coordinate the metal in canonical Fe/Mn SODs (**Figure S8C**). However, following His-tag affinity purification with single-step elution with 300 mM imidazole, all five MiniSOD preparations showed measurable activity in the WST-8-based SOD assay, with mean apparent specific activities ranging from 53.8 U/mg for MiniSOD46 to 145.7 U/mg for MiniSOD9 (**Figure 4E** and **Table S4**). We detected no inhibition in the empty-vector control. However, all five MiniSODs yielded little soluble protein, and their initial eluates contained multiple additional protein bands. We therefore repeated the purification of MiniSOD9, which had the highest apparent activity in the initial screen. After stepwise imidazole elution, we pooled the 300 mM fractions and concentrated them by ultrafiltration; SDS-PAGE of this preparation showed a prominent band just below 10 kDa, consistent with the expected size of the recombinant protein (**Figure S8D**). Manganese supplementation during recombinant expression affected the measured activity of MiniSOD9, with the highest mean apparent activity obtained at 1 mM MnCl_2_ (529.6 U/mg) (**Figure 4F**). Target-protein enrichment, the absence of detectable activity in the empty-vector control, and the response to manganese during expression support MiniSOD-associated activity in the WST-8 assay, although direct confirmation of superoxide dismutation, metal dependence, and the catalytic mechanism requires further biochemical characterization.

### Extensive biosynthetic potential enables the discovery of bioactive metabolites

Microbial natural secondary metabolites encoded by biosynthetic gene clusters (BGCs) play important ecological roles, mediating interference competition, nutrient acquisition and protection against abiotic stress, and thereby facilitating adaptation to extreme environments^68,69^. We predicted 33,233 BGCs in 7,563 SGBs, an average of 4.39 BGCs per BGC-positive representative MAG, compared with the reported value of 3.32 in the global soil catalog^14^. We also identified over 9,000 BGCs encoding ribosomally synthesized and post-translationally modified peptides (RiPPs) from 39 phyla, nearly 7,000 non-ribosomal peptide synthetase (NRPS) clusters from 30 phyla, 6,335 terpene gene clusters from 33 phyla, and 5,561 polyketide synthase (PKS) clusters from 37 phyla (**Figure S9A**). Unlike the catalogs from global soil^14^, global marine^70^, and Earth’s microbiomes^71^, in which Pseudomonadota contributed the greatest biosynthetic potential, our catalogue was dominated by Actinomycetota with 2,786 SGBs (75.75% of the phylum) encoding 11,735 BGCs with 2,180 NRPS, 3,300 RiPPs, 1,962 terpene, 1,644 PKS, 25 saccharide, and 2,625 other BGCs, highlighting Actinomycetota as the largest contributor to the biosynthetic potential of Xinjiang desert microbiomes (**Figure 5A**). Pseudomonadota ranked second, with 1,172 SGBs encoding 5,210 BGCs, followed by Acidobacteriota, with 493 SGBs encoding 3,772 BGCs (**Figure 5A**). In addition, biosynthetic potential was broadly distributed but differed markedly among microbial lineages and regions. We clustered the BGCs into 18,371 gene cluster families (GCFs) and found that more than 90% of GCFs were phylum-specific (**Figure S9B**). Of the 6,154 GCFs identified in Actinomycetota, 94.93% were detected exclusively within this phylum, whereas 87.76-93.15% of the GCFs in the phyla Pseudomonadota, Acidobacteriota, Planctomycetota, and Myxococcota were phylum-specific clusters. Among regions, 83.34% of the 10,231 GCFs detected in Junggar were not recovered elsewhere, while the corresponding region-specific proportions in the other four regions ranged from 51.63 to 69.65% (**Figure S9C**). These patterns indicate both taxonomic and geographic partitioning of biosynthetic diversity with a higher proportion of GCFs restricted to individual phyla than to individual regions. These partitioning supports sampling across both taxonomic and geographic boundaries to capture biosynthetic diversity.

**Figure 5.**
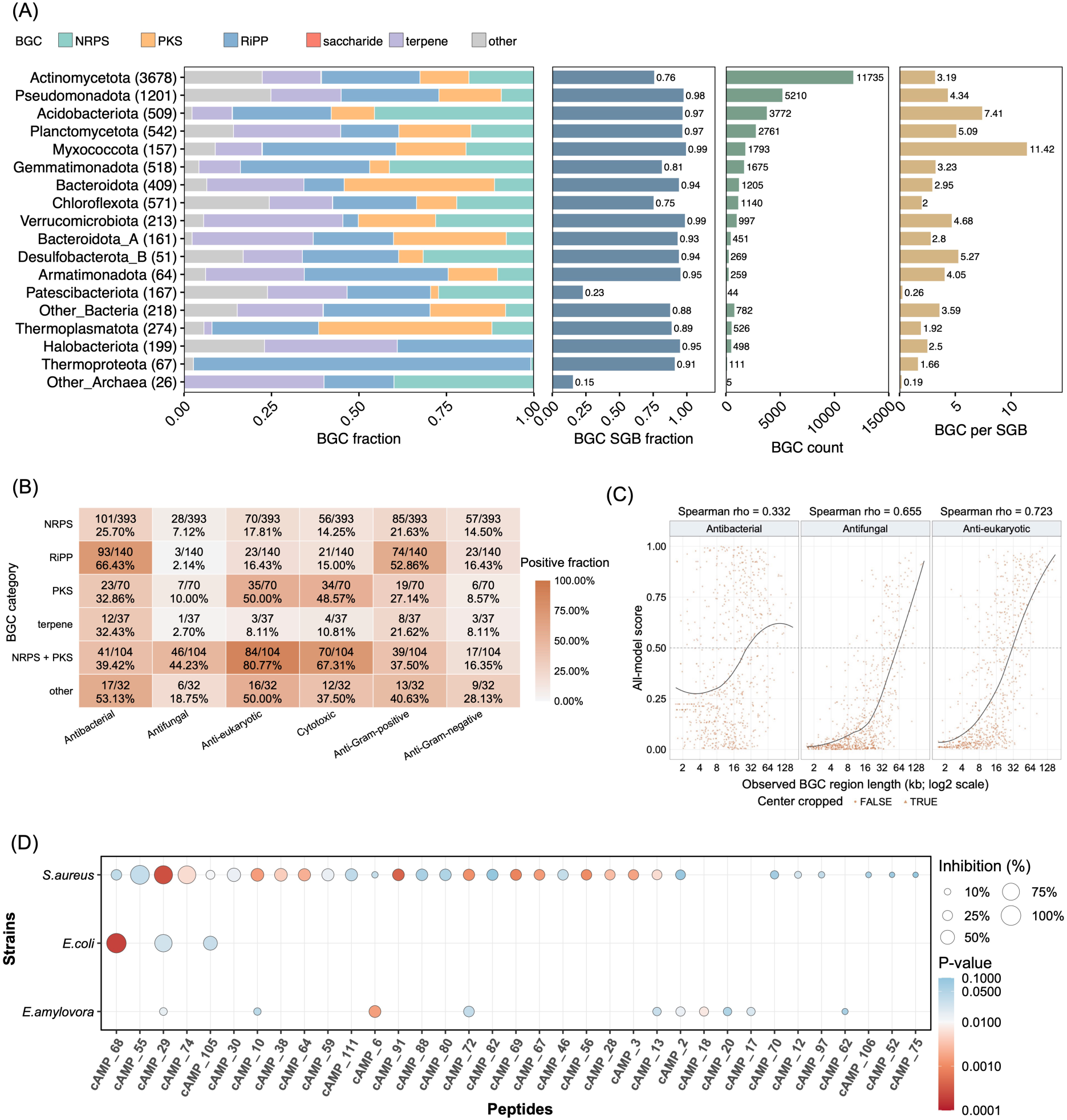
Biosynthetic potential of Xinjiang desert microbiomes. **(A)** The top 16 phyla are ordered by total BGC count. From left to right: BGC-class composition within each phylum (NRPS, PKS, RiPP, saccharide, terpene and other); the fraction of SGBs in the phylum carrying at least one predicted BGC; the total number of BGCs detected; and the mean number of BGCs per SGB. **(B)** Predicted bioactivity profiles of different BGC classes identified in UBA5704. (**C**) Relationships between UBA5704 BGC length and predicted bioactivity scores for the antibacterial, antifungal and anti-eukaryotic models. Points represent individual BGCs, colored according to whether the cluster was center-cropped by antiSMASH; the curve shows the fitted trend. **(D)** Antibacterial activity of synthesized cAMPs against *S. aureus*, *E. coli* and *E. amylovora*. Bubble size indicates the growth-inhibition; color indicates the associated P value. Growth inhibition was measured as the reduction in OD_600_ relative to the untreated growth control after 16 h. Blank positions indicate that no significant inhibition was detected. See also Figure S9 and Table S5.

We next prioritized biosynthetically rich lineages for candidate bioactivity prediction^70,72^. Myxococcota and Acidobacteriota exhibited the highest mean number of BGCs per MAG at the phylum level, while family-level analysis identified UBA5704 within Acidobacteriota as having the highest mean number of BGCs per MAG (**Figure 5A** and **Figure S9D**). All 24 UBA5704 MAGs recovered from the sampled deserts other than Lop Nur harbored BGCs, collectively encoding 776 clusters with an average of 32.33 BGCs per MAG (**Figure S9E**). Individual BGCs ranged from 1.50 to 176.40 Kb in length, consistent with previous reports of exceptionally large biosynthetic clusters (>270 Kb) in soil-derived UBA5704 genomes^14,71^. Although a modified peptide with protease-inhibitory activity has been characterized from a UBA5704-associated biosynthetic pathway^71^, the bioactivities of metabolites encoded by this family remain largely unexplored^73^. We therefore applied BGC-MLM^74^ to predict the bioactivity potential of UBA5704 BGCs. In total, 415 of the 776 BGCs (53.48%) were predicted to encode metabolites with at least one of the six assessed activities, with antibacterial, antifungal, anti-eukaryotic, and cytotoxic predictions accounting for 36.98%, 11.73%, 29.77%, and 25.39% of BGCs, respectively (**Figure S9F**). Predicted activity profiles varied across BGC categories. RiPP BGCs had the highest proportion of antibacterial predictions (66.43%), whereas BGCs annotated as hybrid NRPS and PKS categories had the highest proportions of antifungal (44.23%), anti-eukaryotic (80.77%), and cytotoxic (67.31%) predictions (**Figure 5B**). BGCs predicted positive for each of these four activities were longer than their negative counterparts (Wilcoxon tests, adjusted P < 0.001) (**Figure S9G**). In particular, antifungal-positive BGCs had a median length of 54.19 Kb, compared with 11.89 Kb for antifungal-negative BGCs. Antifungal and anti-eukaryotic prediction scores showed strong positive correlations with BGC length (Spearman’s ρ = 0.66 and 0.72, respectively), whereas the association for antibacterial scores was weaker but remained significant (ρ = 0.33; all adjusted P < 0.001) (**Figure 5C**). These predictions identify UBA5704 as a promising source of candidate antifungal or anti-eukaryotic metabolites, particularly those associated with longer NRPS/PKS-containing BGCs and provide priorities for subsequent structural characterization and experimental validation.

The abundant RiPP BGCs in the XDesert catalog represent a promising source of potentially bioactive metabolites. We focused on 879 BGCs containing identifiable core-peptide sequences, comprising 458 lassopeptide, 414 lanthipeptide, five thiopeptide, and two hybrid lassopeptide–lanthipeptide clusters (**Figure S9H**). BGC-MLM predicted antibacterial potential for 688 of these clusters (78.27%) recovered across all five deserts, whereas antifungal, anti-eukaryotic, and cytotoxic activities were predicted for 4.10%, 9.33%, and 9.22% of the clusters, respectively (**Figure S9I**). We then applied DeepSeMS to predict chemical structures for the 688 antibacterial candidates and compared the predicted structures with known compounds in MIBiG 3.1^75^. Among the 658 RiPPs for which structures were predicted, 295 (44.83%) had at least one candidate structure with a Morgan fingerprint-based Tanimoto similarity ≥0.70 to a reference compound. Matches included duramycin, cinnamycin, lariatin, and siamycin/aborycin-related structures (**Figure S9I**), whose reference compounds have documented antibacterial activities^76–80^. The remaining 363 RiPPs (55.17%) yielded no predicted structures reaching this similarity threshold, might indicating structural novelty or suggesting candidates for further chemical characterization.

We next predicted candidate antimicrobial peptides (cAMPs) directly from the 1,347 unique core-peptide sequences identified in RiPP BGCs, using Attention-, LSTM- and BERT-based deep-learning models, and retained 129 candidate sequences with confidence score >0.5 in all models. Of these, 69 peptides were chemically synthesized and tested against the Gram-positive *Staphylococcus aureus* ATCC 12600, and Gram-negative *Escherichia coli* ATCC 25922 and *Erwinia amylovora* NCMRF(XJ)103551, the causal agent of fire blight, a devastating plant disease affecting apples, pears, and other members of the rose family in Xinjiang. Of the 69 peptides tested, 35 (50.72%) showed measurable growth inhibition of targeted bacteria (**Figure 5D**). For example, cAMP_29 inhibited *S. aureus*, *E. coli*, and *E. amylovora* by 86.28%, 77.77%, and 14.57%, respectively. cAMP_68 exhibited the strongest inhibition of *E. coli* (98.69%) and also inhibited *S. aureus* by 27.49%, whereas cAMP_55 and cAMP_74 showed pronounced activity against *S. aureus*, with inhibition achieving 91.37% and 81.78%, respectively. Though these results did not establish the activities of their naturally modified RiPP products, it validates the catalog as a source of bioactive peptides and define a focused set of candidates for subsequent dose-response, selectivity, and mechanism-of-action studies.

## Discussion

As the largest genome-resolved catalog of desert microorganisms to date, our XDesert catalog expands genomic representation of desert microorganisms with 9,025 species-level representative genomes, over 98% of them lacked species-level assignments. The high unclassified proportion persisted among near-complete genomes, and direct clustering with published desert and soil collections showed little overlap. XDesert exhibited a higher proportion of species-level unclassified genomes than reported for global soil^14^, global marine^70^, hadal^40^, and glacial^81^, highlighting its extensive taxonomic novelty. Read mapping also revealed strong regional partitioning. Mountain barriers and environmental contrasts provide plausible explanations for this structure^17,82,83^. The null-model results are consistent with heterogeneous selection in the four regions analyzed, supports environmental filtering as an important assembly process. The functional modules did not follow a single pattern. ARG and MRG profiles were regionally structured, with shared resistance classes carried by different host assemblages, and co-carriage extends observations from other soil resistomes^52,84^. CRISPR-Cas system prevalence and subtype composition differed among phyla, while overall detection was within the range of the soil and permafrost comparison datasets^14,57,58^. DNA-repair repertoires showed relatively modest regional shifts and lineage-dependent scaling, whereas SOD prevalence was consistently high across regions despite differences in enzyme-family representation. These patterns support shared defense and maintenance capacities with distinct regional and taxonomic configurations, rather than uniform functional convergence.

Our catalog also provides candidates for biochemical and biosynthetic investigation. All six canonical Fe/Mn-SOD preparations exhibited measurable superoxide-scavenging activity. Intriguingly, five MiniSOD preparations also inhibited WST-8 reduction despite retaining the conserved C-terminal DVWEH motif but lacking both N-terminal histidine ligands of the canonical metal center^61^. Although many MiniSODs may represent truncated fragments of canonical SODs, these observations raise the possibility that shortened SOD-derived polypeptides retain superoxide-scavenging capacity. Target-protein enrichment, the inactive empty-vector and the response of MiniSOD9 to manganese supplementation support this interpretation. Nevertheless, further biochemical and structural studies are needed to establish intrinsic catalytic activity, metal dependence, and physiological function is needed before therapeutic applications can be evaluated^85,86^. Biosynthetic mining yielded a complementary resource. Actinomycetota contributed the largest share of BGCs, contrasting with the Pseudomonadota-dominated catalogs of global soil^14^, global marine^70^, and Earth’s microbiomes^71^. Combined with the antifungal potential predicted for the acidobacterial family UBA5704, antibacterial potential predicted for RiPPs, and 35 of 69 synthetic peptides showing growth inhibition, these results reveal a diverse and distinctive reservoir of secondary metabolites with substantial pharmaceutical potential. XDesert therefore combines species-level genomic coverage with testable hypotheses about microbial defense and biosynthesis, providing a foundation for comparative ecology and targeted bioprospecting^87^.

## Limitations of the study

XDesert represents the recoverable fraction of microbial diversity from short-read metagenomes, therefore does not capture the full diversity of these ecosystems. Incomplete or fragmented MAGs can limit the detection of genes, operons, and BGCs. Uneven regional sampling and detection limits constrain biogeographic inference, and detection in only one region does not demonstrate endemism. Sampling was restricted to surface soils collected within one season, and the available environmental variables cannot disentangle environmental filtering from dispersal and historical effects. Functional annotations indicate genetic potential but do not establish gene expression, mobility, ecological function, or adaptive benefits *in situ*. SOD assays were restricted to a small subset of candidates, and some MiniSODs may represent truncated fragments of canonical SODs resulting from incomplete assembly or gene prediction errors. MiniSOD-associated WST-8 inhibition requires orthogonal validation to establish intrinsic catalytic activity, exclude contributions from co-purifying proteins and clarify metal dependence and catalytic mechanism. The predicted bioactivities and chemical structures of BGCs products remain to be verified by isolating and characterizing the compounds. Growth inhibition by synthetic RiPP-derived core peptides in a single-concentration, three-strain screen does not establish potency, selectivity, or the activity of naturally modified products.

## Data availability

The metagenomic sequencing data has been deposited into the CNGB Sequence Archive (CNSA) of China National GeneBank DataBase (CNGBdb) with accession number CNP0006127. The 9,025 SGBs from XDesert catalog are available at figshare (10.6084/m9.figshare.34028205).

## Acknowledgements

This work was supported by the Regional Collaborative Innovation Special Fund of Xinjiang Uygur Autonomous Region (Shanghai Cooperation Organization Science and Technology Partnership Program and International Science and Technology Cooperation Program) (No. 2025E01060), the Science and Technology Development Program Guided by the Central Government for Local Regions in Xinjiang Uygur Autonomous Region (No. ZYYD2025ZY01), the National Natural Science Foundation of China (Nos. 42576113, 32541093, 32472489, 31922070, and U2106228), the Basic Research Program of Jiangsu Province (No. BK20233003), and the Shenzhen Science and Technology Program (No. SYSPG20241211173844007).

## Author contributions

L.J., ZD.Z, and J.C. developed the concept and managed the project. L.J., ZD.Z, ZM.Z, J.Z., and L.Z. oversaw field sample collection. Q.J., L.P., D.W., L.Z., H.C., Y.B., Y.C., and X.J. generated the sequencing data and conducted the experiments. J.C., ZM.Z, J.Y., T.C., R.D., Y.L., Y.S., F.W., Y.W., Y.B., and CM.Z. led data analysis and visualization. J.C., ZM.Z, and ZD.Z drafted the manuscript. L.J., H.H., S.L., K.K., and G.F. supervised the project administration and manuscript preparation. All authors contributed to data interpretation and manuscript preparation.

## Methods

### Sample collection

Samples were collected between late August and early September 2023 across five desert regions of the Xinjiang Uygur Autonomous Region, northwestern China. At elevations of −134 to 1,345 m, we collected 89 soil samples from 23 sites in the Junggar Basin, 102 samples from 51 sites in the Turpan-Hami Basin, and 39 samples from 15 sites in the Taklimakan Desert. Seven additional samples were collected along a local radiation gradient in the former nuclear weapons testing region at Lop Nur, adjacent to Taklimakan. We collected 22 samples from sites on the Pamir Plateau at elevations of 1,658-4,732 m. At each site, an unvegetated area was selected, and the surface topsoil was removed. Soil was collected at a depth of 10-20 cm with a shovel sterilized with ethanol between samples. Approximately 20-30 g was transferred to a 50 mL centrifuge tube, kept below −20 °C during transport, and stored frozen in the laboratory until DNA extraction. In total, 259 soil samples from the five desert regions were used for metagenomic sequencing.

### Environmental factors analysis

Climate-related environmental variables were extracted for each sampling location from gridded datasets covering China. Monthly precipitation and mean air temperature were obtained from 1-km gridded datasets (0.0083333° spatial resolution) generated by Delta downscaling of the Climatic Research Unit 0.5° product using WorldClim high-resolution climatology. The datasets were evaluated against observations from 496 independent meteorological stations^88^. Precipitation and temperature values, supplied at scales of 0.1 mm and 0.1 °C, respectively, were converted to millimetres and degrees Celsius. Monthly potential evapotranspiration (PET, 1-km resolution) was derived from gridded monthly mean, minimum, and maximum temperatures using the Hargreaves formulation^89^: PET = 0.0023 × S_0_ × (T_max_ − T_min_)^0.5^ × (T_mean_ + 17.8), where S₀ is theoretical top-of-atmosphere solar radiation and temperature is expressed in degrees Celsius. Mean relative humidity was obtained from a 1-km monthly dataset downscaled from ERA5-Land monthly reanalysis (native resolution, 0.1°). Surface solar radiation was obtained from a 0.05° product derived from hourly Multi-functional Transport Satellite imagery and China Meteorological Administration ground observations using a deep-learning model^90^. Raster values were matched to sample coordinates and extracted for the target summer months.

### DNA extraction, library construction, and metagenomic sequencing

Total metagenomic DNA was extracted from 1-2 g of each soil sample with the MGIEasy Environmental (Meta) DNA Extraction Kit (SD04T-384, 384 RXN) according to the manufacturer’s instructions. Libraries were prepared with the MGIEasy Fast Enzymatic DNA Library Prep Set V2.0 and converted to DNA nanoball libraries as previously described^40^. Paired-end sequencing (2 × 150 bp) on the DNBSEQ-T7 platform yielded a mean of 79.86 Gb of raw data per sample.

### Metagenomic assembly and microbial genome binning

Raw sequencing reads were processed with SOAPnuke (v1.6.0) using the parameters “-c 0 -l 20 -q 0.2 -n 0.05 -Q 2” to remove adapter-contaminated, low-quality, and duplicate PCR reads^91^. Reads from each each sample were assembled independently with MEGAHIT (v1.2.9) using the primary parameter “-meta-large preset”^92^. For samples from the Junggar Basin, Turpan-Hami Basin, and Taklimakan Desert, the multiple-sample binning approach was conducted for the microbial genome recovering. Briefly, clean reads from each focal sample and nine samples from the same or neighbouring sites were mapped to the focal assembly to generate differential-coverage profiles. Binning was then performed on the assembled contigs with the multi-sample coverage information by using MetaBAT2^93^. For Lop Nur and Pamir Plateau samples, the limited sample size meant that individual-sample binning was conducted first. The binning analysis was performed independently by using the MetaBAT2, MaxBin2, and CONCOCT algorithms through the MetaWRAP workflow^94^. In parallel, reads from all samples within the two regions were mapped to each focal assembly, and an additional multi-sample binning was performed by using MetaBAT2. All candidate bins were refined by using the MetaWRAP bin_refinement module to generate the final metagenome-assembled genomes (MAGs) for each sample. The genomic completeness and contamination of each MAG were estimated by CheckM (v1.2.3)^95^. MAGs with genomic completeness ≥50% and contamination ≤10% were retained, yielding 14,205 medium- to high-quality MAGs. All retained MAGs were dereplicated by using dRep (v2.0.0) at 95% average nucleotide identity (ANI)^96^, yielding 9,025 non-redundant SGBs that constituted the XDesert catalog. Representative MAGs were assigned sequentially to three mutually exclusive strata using estimated completeness, contamination, and a quality score (QS, defined as QS = completeness − 5 × contamination): (i) near-complete, with completeness ≥90%, contamination ≤5%, and QS ≥50; (ii) an substantial-quality, comprising remaining SGBs with completeness ≥70%, contamination ≤10%, and QS ≥50; and (iii) the remaining medium-quality MAGs meeting completeness ≥50% and contamination ≤10%. Taxonomic assignment of all SGBs was performed using the Genome Taxonomy Database Toolkit (GTDB-Tk, v2.4.0) against GTDB release 220 with the classify_wf function^97^. The bacterial and archaeal marker-gene alignments produced by GTDB-Tk were used to construct separate phylogenetic tree by FastTree (v2.1.1)^98^, respectively. Trees were annotated and visualized by the Interactive Tree of Life (iTOL)^99^.

### Microbial community composition, diversity, and assembly analysis

Clean reads from each soil sample were mapped to the non-redundant SGBs by using CoverM (v0.7.0)^100^. Taxon-level abundance profiles from phylum to species were generated by summarizing MAG abundances according to GTDB-Tk taxonomic assignments. Besides, as an independent read-based assessment, taxonomic profiles were also generated directly from clean reads by Sylph (v0.9.0) against the globdb_r226 database^101^, and compared with the taxonomic profiles which were generated based on genome catalogue.

Alpha-diversity indices and Bray-Curtis dissimilarities were calculated from MAG abundance profiles using “vegan” package in R (v4.1.0). Differences in community composition were visualized by principal coordinates analysis (PCoA) and tested by permutational multivariate analysis of variance (PERMANOVA). The db-RDA was used to quantify associations between environmental factors and community composition. We also used the MaAsLin2 package in R and LEfSe to identify taxa associated with individual desert regions.

Given the limited number of samples from Lop Nur (n = 7), we excluded this region from microbial co-occurrence network and community assembly analyses because the sample size was insufficient for robust inference. Community assembly processes were evaluated for both MAG-based and read-based abundance profiles by calculating the normalized and modified stochasticity ratios (NST and MST) with the R package “NST”, and by calculating the beta nearest-taxon index (βNTI) using R package “iCAMP”. The MAG co-occurrence networks were constructed from abundance profiles, and node degree, betweenness centrality, and other topological properties were calculated. The keystone taxa were identified from network centrality metrics and compared among regions.

### Antibiotic- and metal-resistance gene profiling

Coding gene sequences (CDSs) were predicted from SGBs with Prokka (v1.14.5)^102^. Predicted proteins were then functionally annotated with eggNOG-mapper (v2.1.12)^103^ against the eggNOG database (v5.0.2), yielding annotations in the following categories: KEGG Orthology (KO), Clusters of Orthologous Groups (COG), Gene Ontology (GO), CAZyme, and Pfam categories. These annotations were subsequently used for functional analyses.

To detect antibiotic resistance genes (ARGs) in the SGBs, protein sequences were subjected to the Resistance Gene Identifier (RGI v6.0.4) and aligned against the Comprehensive Antibiotic Resistance Database (CARD v4.0.0) with default parameters ^104^. Based on the RGI prediction results, only high-confidence hits classified as “Strict” or “Perfect” were retained. An MAG × ARG gene matrix was constructed based on the ARG detection results, and the sample-level ARG × Sample abundance matrix was calculated by integrating the MAG × ARG matrix with the MAG × Sample abundance profile.

Metal resistance genes (MRGs) were identified using 485 experimentally validated reference sequences from Antibacterial Biocide and Metal Resistance Genes Database (BacMet2)^105^. Protein sequences from SGBs were aligned against this reference sequence set using Diamond (v2.1.8.162) BLASTp algorithm with parameters “--id 80 --query-cover 75 – sensitive”^106^. Alignment results were sorted by bitscore in descending order, and for each query protein, only the best hit was retained. Based on the best hits, an MAG × MRG gene matrix was constructed, and the sample-level MRG abundance matrix was subsequently calculated.

To examine co-carriage within individual genomes, SGBs containing both ARGs and MRGs were selected. CARD annotations were summarized to drug classes and BacMet2 annotations to metal types, generating a binary MAG × resistance-class matrix. Heatmaps were generated with ComplexHeatmap (v2.22.0) and grouped by sampling region. SGBs were additionally classified as ARG only, MRG only, or both (harbouring ARG and MRG together). GTDB-Tk assignments were used to construct Sankey diagrams linking detection category to species, genus, family, and phylum, and diagrams were rendered with D3.js (v7.8.5).

### CRISPR-Cas system prediction

CRISPR-Cas systems were identified using CRISPRCasTyper (v1.8.0)^107^. A MAG was considered positive for Cas operons or CRISPR arrays when the corresponding Cas operon or CRISPR array prediction output contained at least one record. Incidence rates were calculated as the percentage of positive MAGs within each desert region. Cas subtype distributions were summarized for phyla represented by at least 50 SGBs. Hybrid predictions were combined as “Hybrid”, I-F_T was renamed I-F, and subtypes belonging to the IV, V, or VI type were merged respectively. Cas protein and spacer counts were extracted directly from the corresponding CRISPRCasTyper output files. Their densities were normalized by MAG size and expressed as counts per Mb. Mean densities and standard errors were calculated by phylum and desert region, with the 20 categories having the highest mean values displayed.

### DNA repair gene analysis

To compare DNA repair gene enrichment among regions, we retrieved a reference list of DNA repair and recombination proteins from the KEGG database (BRITE: 03400). This reference set was subdivided into four primary functional categories, including single-strand break repair (SSBR), double-strand break repair (DSBR), translesion DNA synthesis factors (TLS), and other factors with a suspected DNA repair function. Protein sequences for each SGBs were annotated using eggNOG-mapper as described previously. These functional annotations were mapped to the predefined KEGG Orthology (KO) terms corresponding to the four target categories, and the total number of genes assigned to each KO category was quantified for every individual genome. To evaluate whether microbial genomes recovered from different regions exhibited differential enrichment of DNA repair genes, a scaling-law analysis was applied following established frameworks^108^. The relationship between total genome size (assessed via total gene count) and the abundance of repair-related genes was examined by fitting power-law models. This approach allowed for the systematic comparison of regional patterns while accounting for inherent variations in genome size. All subsequent statistical tests and visual representations, such as the regional distribution plots, were generated in the R environment using the ggplot2 package.

### Superoxide dismutase identification

Protein sequences assigned to EC 1.15.1.1 were extracted and cross-checked against Prokka and Pfam annotations, yielding 12,854 candidate SODs from the desert microbial genome catalog. Fe/Mn-SODs, the most abundant SOD class, were selected for experimental characterization. Candidates with lengths close to the canonical Fe/Mn-SOD subunit length (∼200 aa) and predicted solubility ≥70 were prioritized for synthesis and activity testing^109^. Ten candidates (191-207 aa) with the highest predicted solubility scores finally were selected for gene synthesis and recombinant expression.

Among these, 529 proteins were predicted to be complete, yet they were only 50-150 aa long. The corresponding coding sequences (CDSs) and up to 1,000 bp of flanking sequences on either side were extracted from their respective contigs using Prokka-generated GFF files and oriented in the coding direction. CDS integrity was assessed by examining initiation and termination codons, internal in-frame stop codons, ambiguous nucleotides and divisibility of CDS length by three using the bacterial genetic code (translation table 11). The extracted regions were searched against the full-length Fe/Mn-SODs using BLASTX (E-value ≤ 1 × 10^-5^, minimum alignment length of 20 aa, low-complexity filtering disabled). The best-matching reference was selected based on the cumulative bit score of alignments overlapping each CDS. ORFs were reconstructed by scanning flanking sequences for in-frame initiation and termination codons. Reconstructed ORFs extending the original CDS by ≥10 aa at either end and covering ≥80% of the reference protein were classified as potentially truncated gene predictions. Candidates exhibiting multiple reading frames overlapping the CDS against the same reference or lacking significant CDS-overlapping alignments were classified separately. Candidates located within 3 bp of either contig end were excluded to reduce potential assembly-related artifacts. Potential N-terminal truncation was assessed using the highest-scoring CDS-overlapping alignment in the expected reading frame. Sequences whose alignments excluded ≥20% of the reference protein’s N-terminal region and extended to ≥90% of its full length were classified as predominantly C-terminally aligned. Short SOD-like sequences retaining four conserved residues (Pro, Asp, His and Trp) were provisionally designated MiniSODs. Based on predicted solubility, 41 candidates with predicted solubility scores ≥70 were retained for experimental characterization, including one candidate exhibiting reading-frame discordance. Five candidates yielding sufficient soluble recombinant protein were subjected to enzymatic activity measurements.

### Recombinant SOD expression, purification, and activity assay

Codon-optimized SOD genes were synthesized and cloned into pET-22b(+) between the *Nde*I and *Xho*I sites by COWIN BIOTECH (Jiangsu, China). Full inserts were verified by Sanger sequencing, and constructs were transformed into *E. coli* BL21(DE3). For each construct, 50 μL of glycerol stock was inoculated into 5 mL of LB containing ampicillin (100 μg/mL) and grown at 37 °C for 12 h. A 500 μL aliquot was transferred to 50 mL of the same medium and grown at 37 °C to OD_600_ = 0.6. Expression was induced with IPTG (0.5 mM) in the presence of MnCl_2_ (1 mM), followed by incubation at 20 °C for 18 h. Cells from 24 mL of culture were harvested (8,000 × g, 5 min), washed once with 8 mL of 10 mM phosphate buffer (PBS, pH 7.0), and resuspended in 8 mL of the same buffer. Cells were disrupted on ice by probe sonication at 600 W (3 s pulses with 5 s intervals, 10 min total). Lysates were centrifuged at 12,000 × g for 10 min at 4 °C, and the supernatants were retained as crude extracts.

His-tagged proteins were purified by Ni^2+^ affinity chromatography (Sangon Biotech, Shanghai, China). Columns were equilibrated with 5 mL of buffer A (20 mM phosphate buffer, 200 mM NaCl, 20 mM imidazole, pH 7.0). Crude extracts were loaded, and unbound proteins were washed off with an equal volume of buffer A. SODs were eluted with 3 mL of buffer B, which had the same composition as buffer A except for 300 mM imidazole. This single-step elution was used for the initial purification of all SODs. Eluates were concentrated and desalted in centrifugal ultrafiltration units with a nominal molecular-weight cut-off of 3 kDa or 10 kDa, selected according to target protein mass. Samples were centrifuged at 5,000 rpm and 4 °C, diluted with 2 mL of ultrapure water, and centrifuged again. The dilution–concentration cycle was repeated once. Each spin lasted 60 min for 3 kDa units and 30 min for 10 kDa units. The final retentates were collected as purified enzyme. Protein concentrations were determined by BCA Protein Assay Kit (Beyotime Biotechnology, Shanghai, China). For SDS-PAGE, 16 μL of sample was mixed with 4 μL of 5× loading buffer, heated at 100 °C for 5 min in a metal bath, and cooled to room temperature. Samples were resolved on 12% or 15% precast polyacrylamide gels (Sangon Biotech, Shanghai, China), selected according to protein size. We performed a second purification for MiniSOD9 alone using stepwise imidazole elution. Cell pellets from six 50-mL culture aliquots were each resuspended in 8 mL of PBS. After sonication and clarification as described above, lysates were pooled in pairs, and each pair was loaded onto a separate gravity-flow nickel column. Each column was eluted sequentially with 20, 50, 100, 200, 300, and 500 mM imidazole, with one 3-mL fraction collected at each step. Only the 300 mM fractions from the three columns were pooled, concentrated, and desalted in a single centrifugal ultrafiltration unit with a 3 kDa cutoff.

SOD activity was measured in 96-well plates with the Superoxide Dismutase Assay Kit with WST-8 (Cat#S0101, Beyotime Biotechnology, Shanghai, China) according to the manufacturer’s instructions. Absorbance at 450 nm was measured with an Infinite 200 PRO microplate reader (Tecan Group, Männedorf, Switzerland). One unit was defined as the amount of enzyme producing 50% inhibition of WST-8 reduction under the assay conditions. Specific activity was expressed as units per milligram of protein. Three-dimensional models of the selected SODs were predicted with AlphaFold3. Each target was modeled as two identical protein chains (chains A and B), with one manganese or iron ion assigned to each chain. This setup represents the metal-bound homodimer of characterized Fe/Mn SODs. From the ranked predictions, we selected the model combining the highest overall confidence with metal-coordination geometry consistent with characterized Fe/Mn SOD active sites as the starting structure for simulation.

### Analysis of biosynthetic gene clusters

Biosynthetic gene clusters (BGCs) were predicted using antiSMASH (v7.1.0)^110^. For hybrid BGCs assigned to multiple categories, one BGC count was divided equally among the constituent categories. The 16 phyla contributing the largest total number of BGCs were retained and the remaining phyla were combined as “others” for the visualization, and their proportional contributions to each BGC category were calculated. The gene-cluster families (GCFs) were generated by using BiG-SLICE (v2.0.0) ^111^. The taxonomic and geographic distributions of GCFs was compared among phyla and desert regions to identify the region-specific and shared GCFs.

Potential bioactivities of BGCs, including those from UBA5704 MAGs and the selected RiPP BGCs containing identifiable core-peptide sequences, were predicted using the all model of BGC-MLM^74^. Predictions covered antibacterial, antifungal, anti-eukaryotic, cytotoxic, anti-Gram-positive, and anti-Gram-negative activities. A BGC was classified as positive for an activity when its corresponding prediction score exceeded 0.50, with multiple activity labels permitted per BGC. The 688 RiPP BGCs predicted to have antibacterial potential were subsequently analyzed using DeepSeMS to generate candidate chemical structures represented as SMILES^75^. Predicted structures were compared with reference compounds from active MIBiG 3.1. Structural similarity was calculated using RDKit (v2026.09.2), with 2,048-bit Morgan fingerprints of radius 2 and chirality disabled and quantified using the Tanimoto coefficient. A BGC was considered to have a qualifying structural match if at least one candidate structure exhibited a Tanimoto similarity ≥0.70 to at least one reference compound.

### Antimicrobial peptide prediction and activity assessment

Potential novel antimicrobial peptides (AMPs) were screened from RiPP core peptides. Across 9,410 RiPP BGCs, 1,431 core peptides (1,347 unique sequences) were identified from 879 RiPP clusters. AMP prediction scores were then calculated for these core peptides using a unified deep-learning pipeline incorporating Attention, LSTM, and BERT models as previously described^70,112^. Finally, 129 peptides with prediction scores >0.5 in all three models were considered as candidate AMPs (cAMPs). cAMPs were synthesized by solid-phase peptide synthesis (Shanghai Gill Biochemical Co., Ltd., Shanghai, China). A total of 69 peptides were successfully synthesized at >95% purity, and their molecular masses were verified by mass spectrometry. All 69 synthesized peptides were initially screened for antibacterial activity at a final concentration of 256 μM against the Gamm-positive strain *Staphylococcus aureus* ATCC 12600 and Gamm-negative strain *Escherichia coli* ATCC 25922 and *Erwinia amylovora* NCMRF(XJ)103551. Bacterial inhibition assays were performed according to a previously described method with slight modifications^112^. Briefly, a single colony of the test strain was inoculated into 5 mL of cation-adjusted Mueller-Hinton broth (CAMHB) in a 50 mL centrifuge tube and cultured overnight at 37℃ with shaking at 200 rpm. The overnight culture was then diluted 1:100 (v/v) with fresh CAMHB and incubated under the same conditions until the mid-logarithmic phase (OD_600_ = 0.4-0.6) was reached. Antibacterial activity was assessed using three independent biological replicates, and peptides were classified as positive when they exhibited ≥10.00% growth inhibition relative to the blank-corrected growth control, with a P-value <0.05 (two-sided Welch’s t-test).

