## Supplementary Information for "Xinjiang desert microbiomes reveal exceptional taxonomic novelty and functional diversity"

### Supplementary Figures

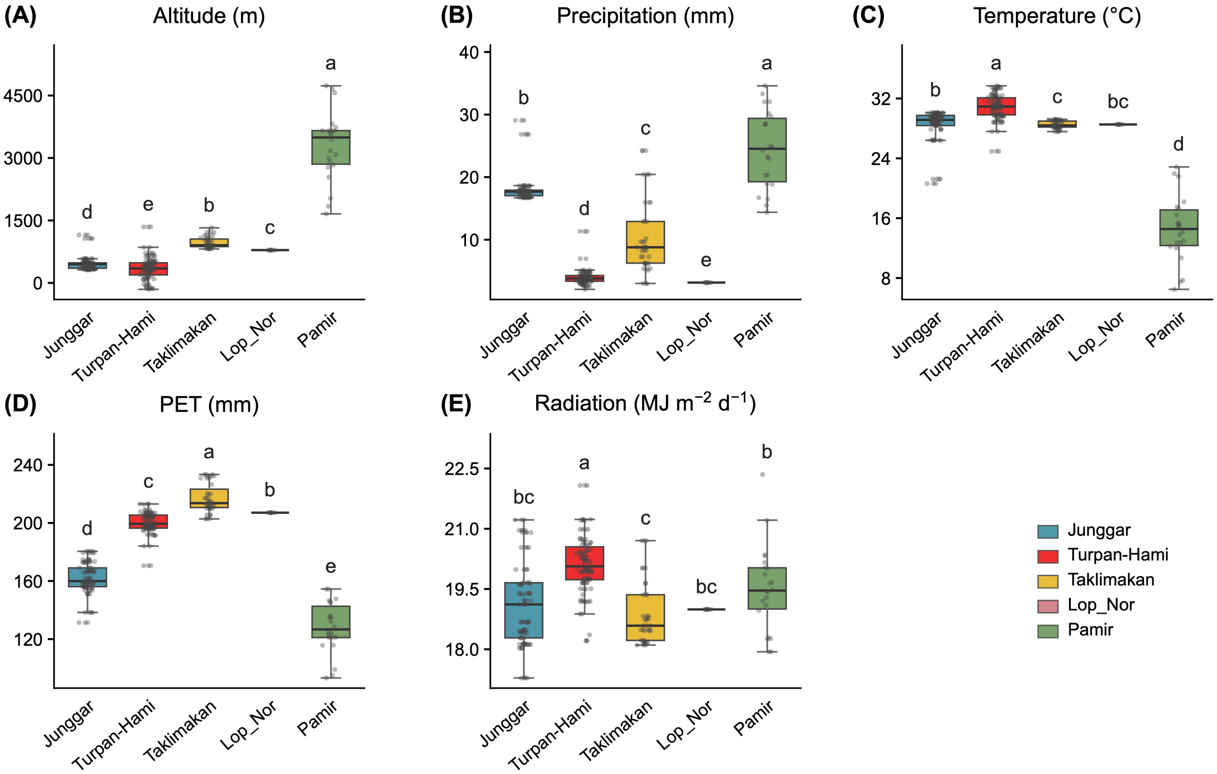


**Figure S1. Environmental variation across desert regions, related to Figure 1. (A-E)** Altitude (A), precipitation (B), temperature (C), potential evapotranspiration (PET; D), and solar radiation (E) across 259 samples from the five desert regions. Box plots are colored by region. Overall regional differences were tested with the Kruskal-Wallis test; P values are shown in each panel. Letters indicate post-hoc two-sided Mann–Whitney U comparisons with Benjamini–Hochberg correction. Regions sharing a letter do not differ significantly (adjusted $P \geq 0.05$).

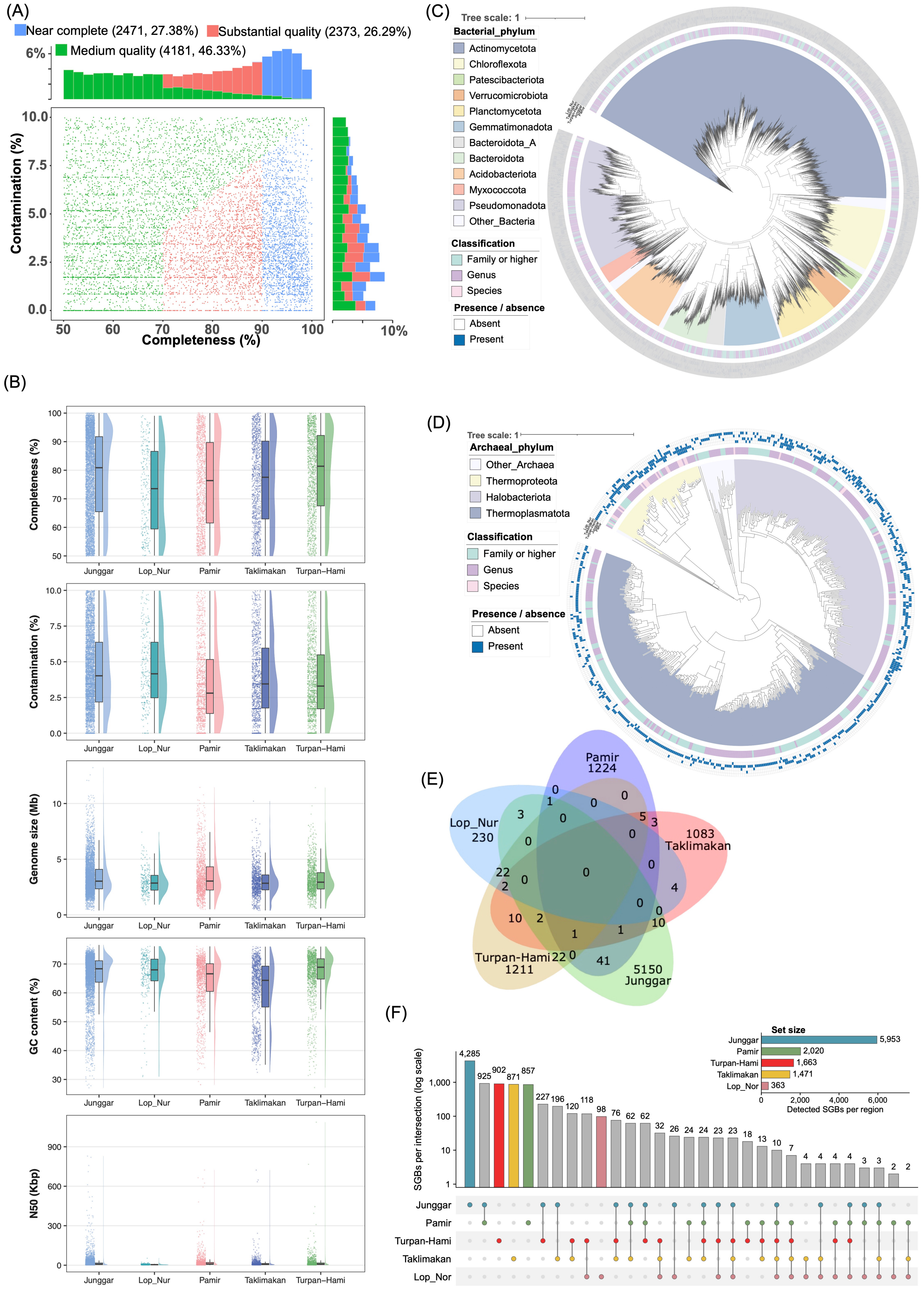

(A)
Near complete (2471, 27.38%)
Substantial quality (2373, 26.29%)
Medium quality (4181, 46.33%)
6%
Contamination (%)
10.0
7.5
5.0
2.5
0.0
50 60 70 80 90 100
Completeness (%)
10%
(B)
Completeness (%)
100
90
80
70
60
50
Junggar Lop_Nur Pamir Taklimakan Turpan-Hami
Contamination (%)
10.0
7.5
5.0
2.5
0.0
Junggar Lop_Nur Pamir Taklimakan Turpan-Hami
Genome size (Mb)
10
5
0
Junggar Lop_Nur Pamir Taklimakan Turpan-Hami
GC content (%)
70
60
50
40
30
Junggar Lop_Nur Pamir Taklimakan Turpan-Hami
N50 (Kbp)
900
600
300
0
Junggar Lop_Nur Pamir Taklimakan Turpan-Hami
(C)
Tree scale: 1
Bacterial_phylum
Actinomycetota
Chloroflexota
Patescibacteriota
Verrucomicrobiota
Planctomycetota
Gemmatimonadota
Bacteroidota_A
Bacteroidota
Acidobacteriota
Myxococcota
Pseudomonadota
Other_Bacteria
Classification
Family or higher
Genus
Species
Presence / absence
Absent
Present
Lop_Nur
Taklimakan
Turpan-Hami
Junggar
Pamir
(D)
Tree scale: 1
Archaeal_phylum
Other_Archaea
Thermoproteota
Halobacteriota
Thermoplasmatota
Classification
Family or higher
Genus
Species
Presence / absence
Absent
Present
Lop_Nur
Taklimakan
Turpan-Hami
Junggar
Pamir
(E)
Pamir 1224
Lop_Nur 230
1083 Taklimakan
Turpan-Hami 1211
5150 Junggar
0
0
1
0
3
0
5
3
0
0
0
0
22
0
2
4
0
0
10
2
10
1
1
22
0
41
(F)
SGBs per intersection (log scale)
1,000
100
10
1
4,285
925
902
871
857
227
196
120
118
98
76
62
62
32
26
24
24
23
23
18
13
10
7
4
4
4
4
3
3
2
2
Junggar
Pamir
Turpan-Hami
Taklimakan
Lop_Nor
Set size
Junggar 5,953
Pamir 2,020
Turpan-Hami 1,663
Taklimakan 1,471
Lop_Nor 363
0 2,000 4,000 6,000
Detected SGBs per region

**Figure S2. Genome quality and phylogenomic diversity across desert regions, related to Figure 1.** **(A)** Completeness and contamination of the 9,025 nonredundant SGBs. Points represent SGB representative MAGs, colored by genome-quality category. The top and right marginal bars show the percentage of MAGs in each completeness and contamination range, respectively (completeness ≥ 90%, contamination ≤ 5). **(B)** Region-wise distributions of core genome features for the 9,025 SGBs. From top to bottom: completeness, contamination, genome size, GC content and contig N50. **(C and D)** Phylogenomic trees of 8,459 bacterial (**C**) and 566 archaeal (**D**) and species-level SGBs. Branches and tips are colored by phylum. Concentric rings indicate novelty class and detected desert regions, from inner to outer. **(E)** Overlap of species-level SGB clusters among the five desert regions, based on the 9,025 nonredundant SGBs. Numbers in the five-set Venn diagram indicate clusters recovered from each exact combination of regions. Of these clusters, 8,898 (98.6%) were recovered from one region and 127 (1.4%) from two or more regions; none was recovered from all five. **(F)** UpSet plot of region-restricted and shared species-level SGB clusters. Colored bars indicate clusters recovered from one region, gray bars indicate clusters shared by two or more regions, and connected dots identify region combinations. The inset shows the species-level set size for each region. A cluster is counted in every region from which a member genome was recovered, so regional totals can sum to more than the 9,025 nonredundant clusters.

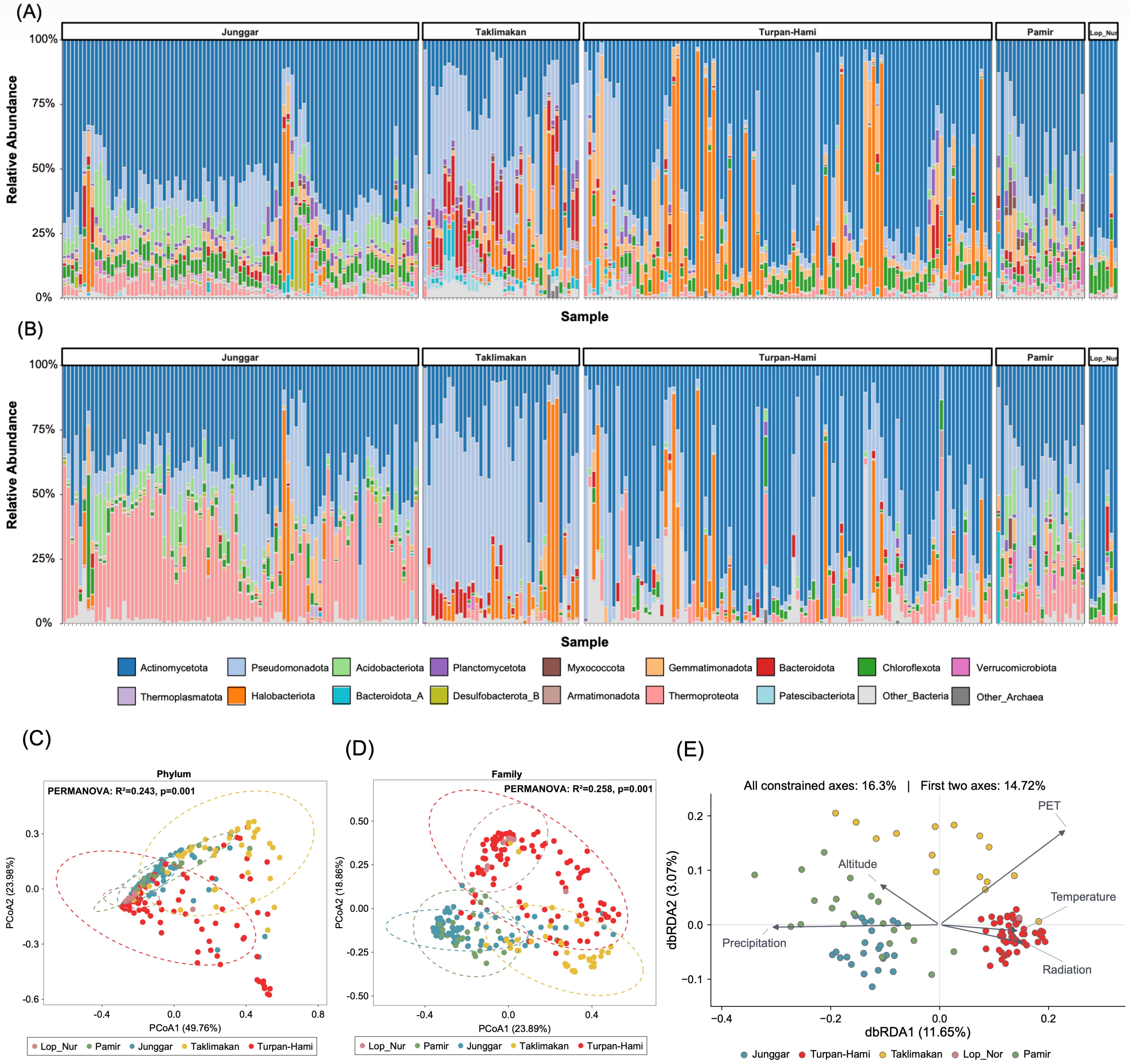


**Figure S3. Sample-level taxonomic composition and region-associated MAGs, related to Figure 2. (A)** Phylum-level relative abundance in individual samples, calculated from CoverM-derived SGB abundance. Samples are grouped by desert region. Colors indicate GTDB phyla; low-abundance phyla are grouped as Others. **(B)** Phylum-level profiles for individual samples estimated independently from read-based Sylph assignments. (**C and D**) PCoA of Bray-Curtis dissimilarity based on phylum abundance (**C**) and family abundance (**D**) profiles. **(E)** Distance-based redundancy analysis (db-RDA) of community composition constrained by altitude, temperature, precipitation, PET, and radiation. Points represent samples, colored by desert region; arrows indicate fitted environmental vectors. The environmental model explains 16.3% of community variation (permutation test, $P = 0.001$). Regional differences were tested by PERMANOVA ($R^2 = 0.233$, $P = 0.001$). Axis labels give the percentage of constrained variation explained by db-RDA1 and db-RDA2.

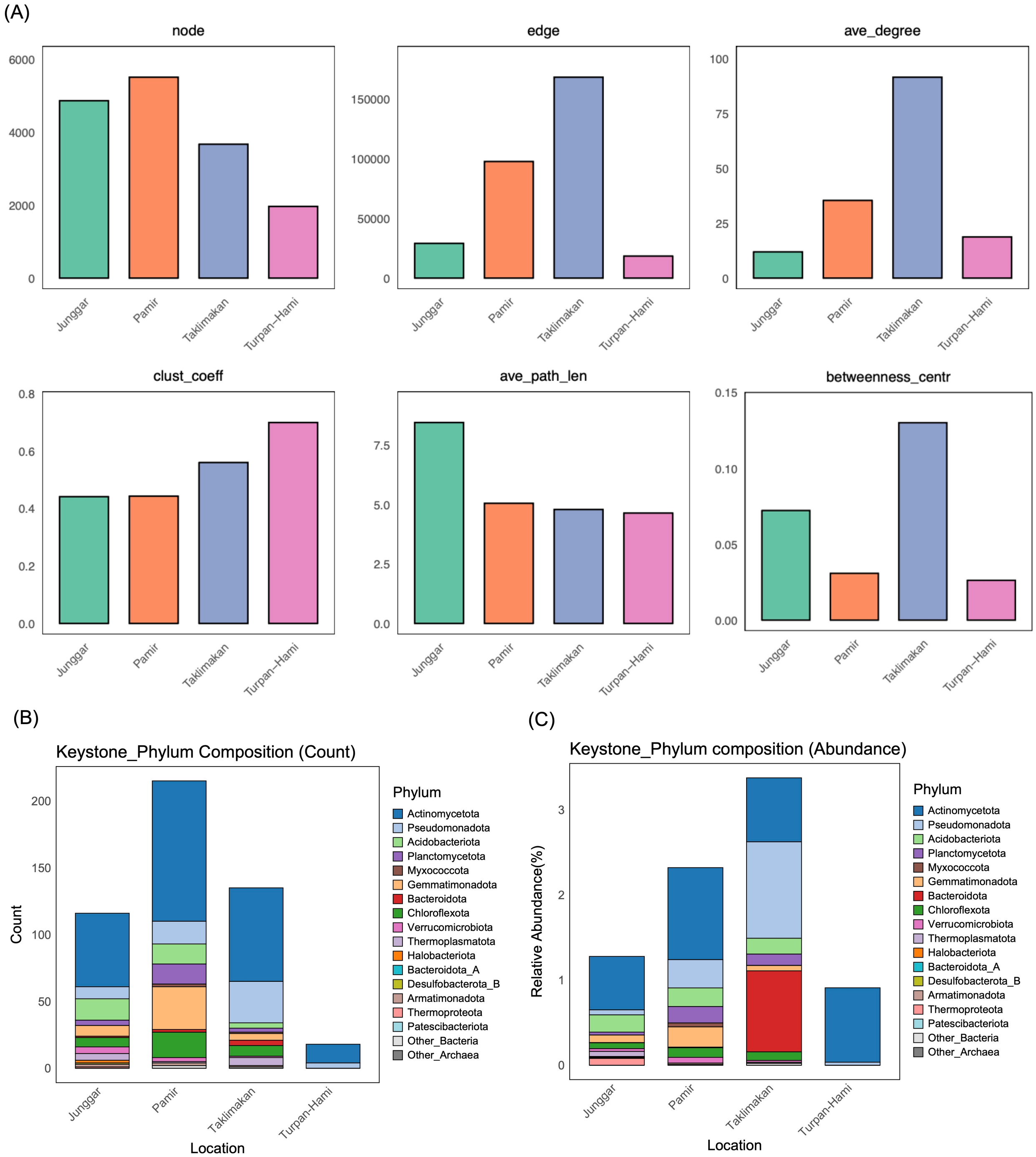


**Figure S4. Regional SGBs co-occurrence networks and putative keystone taxa, related to Figure 2. (A)** Global and node-level properties of MAG co-occurrence networks inferred for each region. The panels show node and edge counts, average degree, clustering coefficient, average path length, and betweenness centralization. **(B)** Phylum composition of putative network hub SGBs, expressed as node counts. Stacked bars show the number of keystone nodes assigned to each GTDB phylum in each desert region; lower-frequency phyla are grouped as Other. **(C)** Phylum composition of putative network hubs expressed as summed relative abundance. Stacked bars show the total relative abundance of keystone nodes assigned to each GTDB phylum in each desert region; lower-abundance phyla are grouped as Other. Putative network hubs were identified as module hubs and connectors from their Zi-Pi network roles.

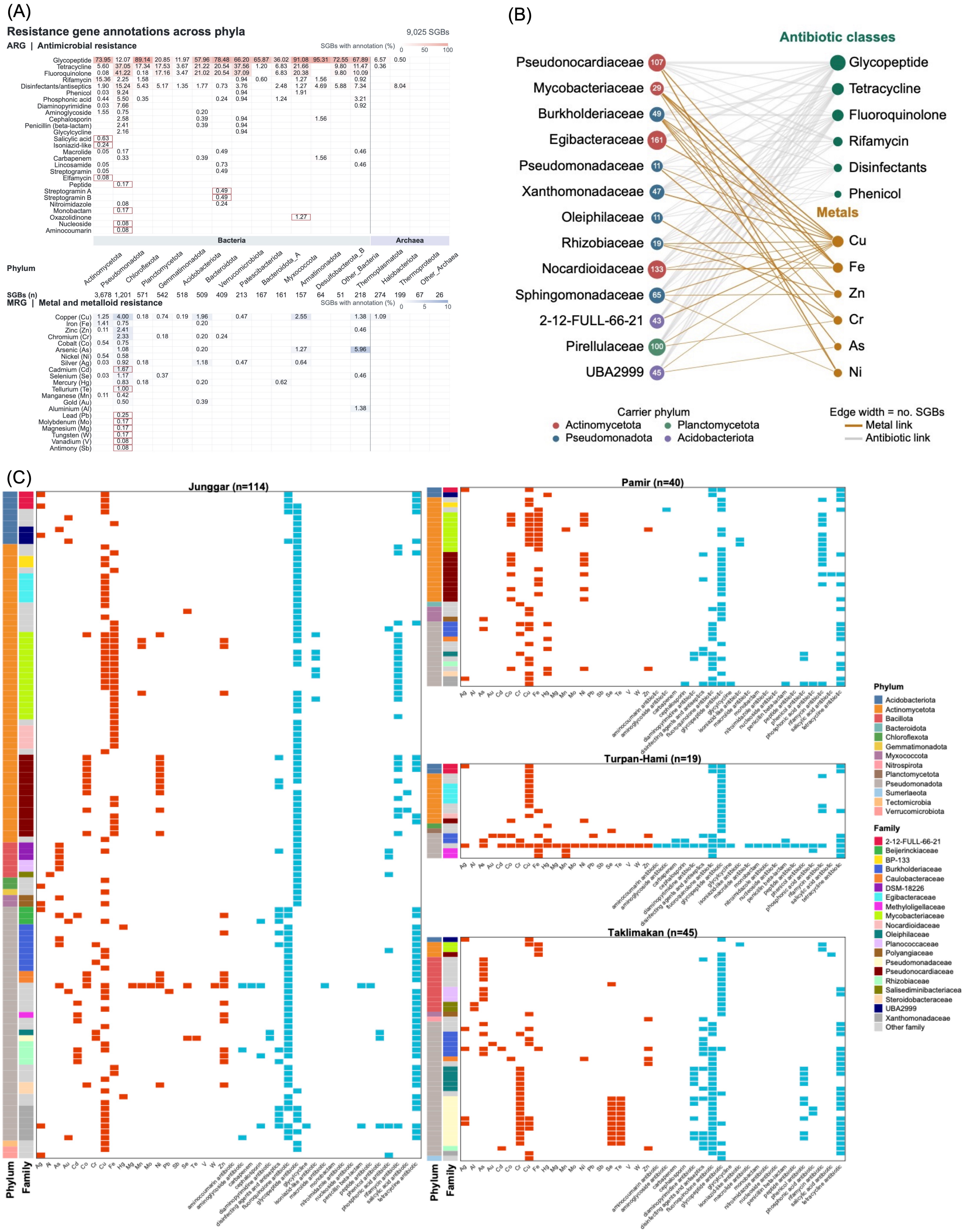

(A)

**Resistance gene annotations across phyla**

9,025 SGBs

| Phylum | Bacteria | | | | | | | | | | | | | | Archaea | | | |
|---|---|---|---|---|---|---|---|---|---|---|---|---|---|---|---|---|---|---|
| | Actinomycetota | Pseudomonadota | Chloroflexota | Planctomycetota | Gemmatimonadota | Acidobacteriota | Bacteroidota | Verrucomicrobiota | Patescibacteriota | Bacteroidota_A | Myxococcota | Armatimonadota | Desulfobacterota_B | Other_Bacteria | Thermoplasmatota | Halobacteriota | Thermoproteota | Other_Archaea |
| **SGBs (n)** | 3,678 | 1,201 | 571 | 542 | 518 | 509 | 409 | 213 | 167 | 161 | 157 | 64 | 51 | 218 | 274 | 199 | 67 | 26 |
| **ARG \| Antimicrobial resistance** SGBs with annotation (%) 0 50 100 | | | | | | | | | | | | | | | | | | |
| Glycopeptide | 73.95 | 12.07 | 89.14 | 20.85 | 11.97 | 57.96 | 78.48 | 66.20 | 65.87 | 36.02 | 91.08 | 95.31 | 72.55 | 67.89 | 6.57 | 0.50 | | |
| Tetracycline | 5.60 | 37.05 | 17.34 | 17.53 | 3.67 | 21.22 | 20.54 | 37.56 | 1.20 | 6.83 | 21.66 | | 9.80 | 11.47 | 0.36 | | | |
| Fluoroquinolone | 0.08 | 41.22 | 0.18 | 17.16 | 3.47 | 21.02 | 20.54 | 37.09 | | 6.83 | 20.38 | | 9.80 | 10.09 | | | | |
| Rifamycin | 15.36 | 2.25 | 1.58 | | | | | 0.94 | 0.60 | | 1.27 | 1.56 | | 0.92 | | | | |
| Disinfectants/antiseptics | 1.90 | 15.24 | 5.43 | 5.17 | 1.35 | 1.77 | 0.73 | 3.76 | | 2.48 | 1.27 | 4.69 | 5.88 | 7.34 | | 8.04 | | |
| Phenicol | 0.03 | 9.24 | | | | | | 0.94 | | | 1.91 | | | | | | | |
| Phosphonic acid | 0.44 | 5.50 | 0.35 | | | | 0.24 | 0.94 | | 1.24 | | | | 3.21 | | | | |
| Diaminopyrimidine | 0.03 | 7.66 | | | | | | | | | | | | 0.92 | | | | |
| Aminoglycoside | 1.55 | 0.75 | | | | 0.20 | | | | | | | | | | | | |
| Cephalosporin | | 2.58 | | | | 0.39 | | 0.94 | | | | 1.56 | | | | | | |
| Penicillin (beta-lactam) | | 2.41 | | | | 0.39 | | 0.94 | | | | | | | | | | |
| Glycylcycline | | 2.16 | | | | | | 0.94 | | | | | | | | | | |
| Salicylic acid | 0.63 | | | | | | | | | | | | | | | | | |
| Isoniazid-like | 0.24 | | | | | | | | | | | | | | | | | |
| Macrolide | 0.05 | 0.17 | | | | | 0.49 | | | | | | | 0.46 | | | | |
| Carbapenem | | 0.33 | | | | 0.39 | | | | | | 1.56 | | | | | | |
| Lincosamide | 0.05 | | | | | | 0.73 | | | | | | | 0.46 | | | | |
| Streptogramin | 0.05 | | | | | | 0.49 | | | | | | | | | | | |
| Elfamycin | 0.08 | | | | | | | | | | | | | | | | | |
| Peptide | | 0.17 | | | | | | | | | | | | | | | | |
| Streptogramin A | | | | | | | 0.49 | | | | | | | | | | | |
| Streptogramin B | | | | | | | 0.49 | | | | | | | | | | | |
| Nitroimidazole | | 0.08 | | | | | 0.24 | | | | | | | | | | | |
| Monobactam | | 0.17 | | | | | | | | | | | | | | | | |
| Oxazolidinone | | | | | | | | | | | 1.27 | | | | | | | |
| Nucleoside | | 0.08 | | | | | | | | | | | | | | | | |
| Aminocoumarin | | 0.08 | | | | | | | | | | | | | | | | |
| **MRG \| Metal and metalloid resistance** SGBs with annotation (%) 0 5 10 | | | | | | | | | | | | | | | | | | |
| Copper (Cu) | 1.25 | 4.00 | 0.18 | 0.74 | 0.19 | 1.96 | | 0.47 | | | 2.55 | | | 1.38 | 1.09 | | | |
| Iron (Fe) | 1.41 | 0.75 | | | | 0.20 | | | | | | | | | | | | |
| Zinc (Zn) | 0.11 | 2.41 | | | | | | | | | | | | 0.46 | | | | |
| Chromium (Cr) | | 2.33 | | 0.18 | | 0.20 | 0.24 | | | | | | | | | | | |
| Cobalt (Co) | 0.54 | 0.75 | | | | | | | | | | | | | | | | |
| Arsenic (As) | | 1.08 | | | | 0.20 | | | | | 1.27 | | | 5.96 | | | | |
| Nickel (Ni) | 0.54 | 0.58 | | | | | | | | | | | | | | | | |
| Silver (Ag) | 0.03 | 0.92 | 0.18 | | | 1.18 | | 0.47 | | | 0.64 | | | | | | | |
| Cadmium (Cd) | | 1.67 | | | | | | | | | | | | | | | | |
| Selenium (Se) | 0.03 | 1.17 | | 0.37 | | | | | | | | | | 0.46 | | | | |
| Mercury (Hg) | | 0.83 | 0.18 | | | 0.20 | | | | 0.62 | | | | | | | | |
| Tellurium (Te) | | 1.00 | | | | | | | | | | | | | | | | |
| Manganese (Mn) | 0.11 | 0.42 | | | | | | | | | | | | | | | | |
| Gold (Au) | | 0.50 | | | | 0.39 | | | | | | | | | | | | |
| Aluminium (Al) | | | | | | | | | | | | | | 1.38 | | | | |
| Lead (Pb) | | 0.25 | | | | | | | | | | | | | | | | |
| Molybdenum (Mo) | | 0.17 | | | | | | | | | | | | | | | | |
| Magnesium (Mg) | | 0.17 | | | | | | | | | | | | | | | | |
| Tungsten (W) | | 0.17 | | | | | | | | | | | | | | | | |
| Vanadium (V) | | 0.08 | | | | | | | | | | | | | | | | |
| Antimony (Sb) | | 0.08 | | | | | | | | | | | | | | | | |

**Figure S5. Taxonomic distributions and ARG-MRG co-occurrence in resistance-carrying SGBs, related to Figure 3. (A)** Detection of antimicrobial and metal resistance gene annotations across phyla. The heatmaps summarize 27 ARG categories (top) and 21 MRG categories (bottom) across 9,025 SGBs. Sixteen phyla are shown individually; the remaining bacterial and archaeal phyla are pooled separately. Each cell gives the percentage of SGBs in that column with at least one annotation in the indicated category. A SGB can contribute to more than one category but is counted only once within each. Blank cells indicate no detection. Red outlines mark categories detected in only one named phylum in this catalog before pooling. **(B)** Bipartite network linking major carrier families to antibiotic classes and metal/metalloid targets. Left nodes represent carrier families, with size indicating the number of carrier SGBs and color indicating phylum. Right nodes represent antibiotic classes and metals/metalloids. Edge width is proportional to the number of SGBs connecting each family to a resistance category. Antibiotic links are gray and metal/metalloid links are brown. **(C)** ARG-MRG co-occurrence in co-carrying SGBs from the Junggar ($n = 114$), Pamir ($n = 40$), Turpan-Hami ($n = 19$) and Taklimakan ($n=45$) desert regions. Rows represent SGBs, annotated by phylum and family; columns indicate metal/metalloid targets and antibiotic drug classes. Filled and white cells indicate presence and absence, respectively.

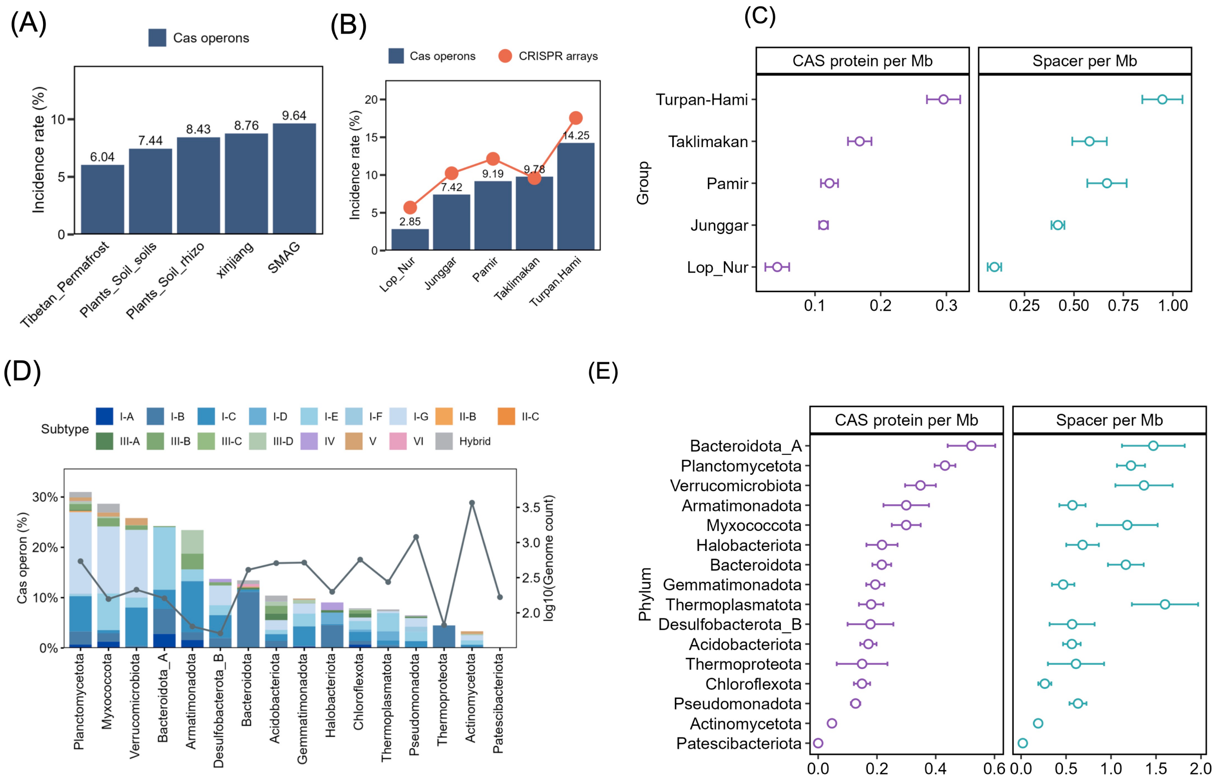



**Figure S6. CRISPR-Cas system across microbial phyla and desert regions, related to Figure 3.** **(A)** Cas operon incidence in this catalog compared with four publicly available MAG catalogs from other soil and permafrost environments. Bars show the percentage of MAGs encoding at least one Cas operon in each catalog. **(B)** Regional incidence of Cas operons and CRISPR arrays. Bars show the percentage of SGBs encoding at least one Cas operon; orange points connected by a line show the percentage encoding at least one CRISPR array. **(C)** Regional densities of Cas proteins (left) and CRISPR spacers (right). Points show mean counts per Mb per SGB; whiskers show 95% confidence intervals. **(D)** Cas operon subtypes by phylum. Stacked bars show the proportion of MAGs assigned to each Cas subtype or with no detected Cas operons. The blue grey line and right axis show the number of MAGs in each phylum. **(E)** Cas-protein and CRISPR-spacer densities by phylum. Points show mean counts per Mb per MAG for Cas proteins (left) and CRISPR spacers (right); whiskers show 95% confidence intervals.

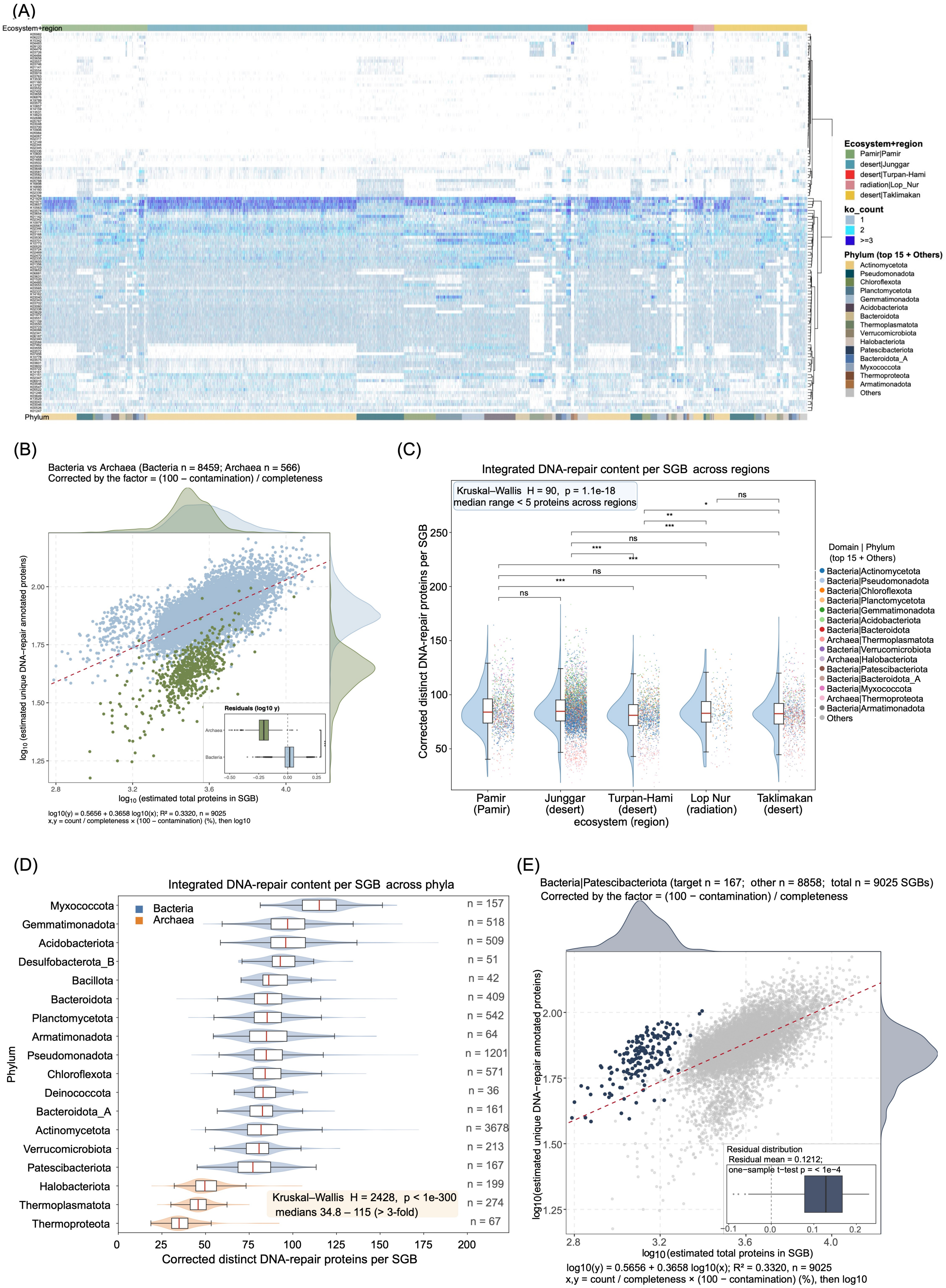

(A)
Ecosystem+region
Phylum
Ecosystem+region
Pamir|Pamir
desert|Junggar
desert|Turpan-Hami
radiation|Lop_Nur
desert|Taklimakan
ko_count
1
2
>=3
Phylum (top 15 + Others)
Actinomycetota
Pseudomonadota
Chloroflexota
Planctomycetota
Gemmatimonadota
Acidobacteriota
Bacteroidota
Thermoplasmatota
Verrucomicrobiota
Halobacteriota
Patescibacteriota
Bacteroidota_A
Myxococcota
Thermoproteota
Armatimonadota
Others
(B)
Bacteria vs Archaea (Bacteria n = 8459; Archaea n = 566)
Corrected by the factor = (100 − contamination) / completeness
$log_{10}$ (estimated unique DNA−repair annotated proteins)
2.00
1.75
1.50
1.25
2.8 3.2 3.6 4.0
$log_{10}$ (estimated total proteins in SGB)
Residuals (log10 y)
Archaea
Bacteria
***
−0.50 −0.25 0.00 0.25
log10(y) = 0.5656 + 0.3658 log10(x); $R^2$ = 0.3320, n = 9025
x,y = count / completeness × (100 − contamination) (%), then log10
(C)
Integrated DNA-repair content per SGB across regions
Kruskal–Wallis H = 90, p = 1.1e-18
median range < 5 proteins across regions
ns
*
**
***
ns
***
***
ns
***
ns
Corrected distinct DNA-repair proteins per SGB
250
200
150
100
50
Pamir (Pamir)
Junggar (desert)
Turpan-Hami (desert)
Lop Nur (radiation)
Taklimakan (desert)
ecosystem (region)
Domain | Phylum (top 15 + Others)
Bacteria|Actinomycetota
Bacteria|Pseudomonadota
Bacteria|Chloroflexota
Bacteria|Planctomycetota
Bacteria|Gemmatimonadota
Bacteria|Acidobacteriota
Bacteria|Bacteroidota
Archaea|Thermoplasmatota
Bacteria|Verrucomicrobiota
Archaea|Halobacteriota
Bacteria|Patescibacteriota
Bacteria|Bacteroidota_A
Bacteria|Myxococcota
Archaea|Thermoproteota
Bacteria|Armatimonadota
Others
(D)
Integrated DNA-repair content per SGB across phyla
Bacteria
Archaea
Phylum
Myxococcota n = 157
Gemmatimonadota n = 518
Acidobacteriota n = 509
Desulfobacterota_B n = 51
Bacillota n = 42
Bacteroidota n = 409
Planctomycetota n = 542
Armatimonadota n = 64
Pseudomonadota n = 1201
Chloroflexota n = 571
Deinococcota n = 36
Bacteroidota_A n = 161
Actinomycetota n = 3678
Verrucomicrobiota n = 213
Patescibacteriota n = 167
Halobacteriota n = 199
Thermoplasmatota n = 274
Thermoproteota n = 67
Kruskal–Wallis H = 2428, p < 1e-300
medians 34.8 – 115 (> 3-fold)
0 25 50 75 100 125 150 175 200
Corrected distinct DNA-repair proteins per SGB
(E)
Bacteria|Patescibacteriota (target n = 167; other n = 8858; total n = 9025 SGBs)
Corrected by the factor = (100 − contamination) / completeness
log10(estimated unique DNA−repair annotated proteins)
2.00
1.75
1.50
1.25
2.8 3.2 3.6 4.0
log10(estimated total proteins in SGB)
Residual distribution
Residual mean = 0.1212;
one−sample t−test p = < 1e−4
−0.1 0.0 0.1 0.2
log10(y) = 0.5656 + 0.3658 log10(x); $R^2$ = 0.3320, n = 9025
x,y = count / completeness × (100 − contamination) (%), then log10

**Figure S7. DNA-repair gene content across the XDesert catalog, related to Figure 3. (A)** Occurrence and copy number of DNA repair-associated KOs across the 9,025 nonredundant SGBs. Rows represent DNA-repair KOs and columns represent SGBs. Cell color indicates per-SGB KO copy number (1, 2, or ≥3 copies); white indicates absence. Top and bottom annotations indicate ecosystem-region group and phylum, respectively. The top 15 phyla are shown individually; remaining phyla are grouped as Others. KOs are hierarchically clustered by similarity in their across-SGB profiles. **(B)** Estimated total protein content and unique DNA repair-annotated proteins in 9,025 SGBs, separated by domain (Bacteria, n = 8,459; Archaea, n = 566). Counts were corrected for genome quality using (100 - contamination)/completeness before log10 transformation. The red dashed line shows the global fit, marginal densities summarize the distributions on each axis, and the inset shows residuals by domain. **(C)** Quality-corrected DNA-repair protein content per SGB across desert-region groups. Counts of distinct proteins assigned to DSBR, SSBR, TLS, and other repair were summed for each MAG and corrected as count/completeness x (100 - contamination). Half-violin plots show distributions, embedded boxes show medians and interquartile ranges, and points represent SGBs colored by domain-phylum group. Overall differences were tested with the Kruskal-Wallis test; brackets indicate pairwise comparisons. **(D)** DNA-repair protein content across phyla, corrected as in (**C**). Phyla represented by at least 30 SGBs are shown, ordered by median content and colored by domain. **(E)** Deviation from the genome-size relationship in Patescibacteriota. These SGBs are highlighted against all other SGBs in the total-protein versus DNA-repair plot; the inset shows residuals from the global fit.

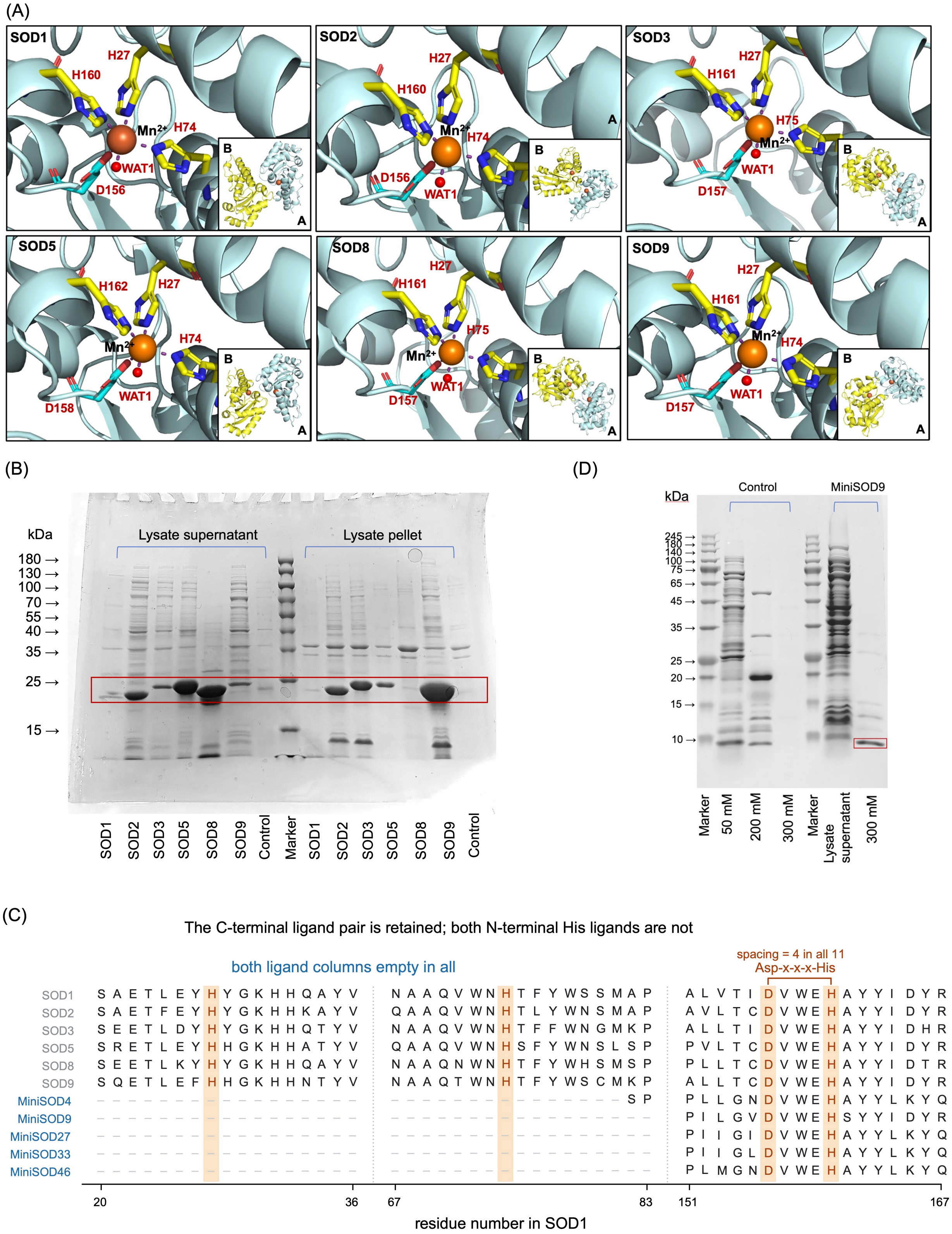

(A)
SOD1
H27
H160
$Mn^{2+}$
H74
WAT1
D156
B
A
SOD2
H27
H160
A
$Mn^{2+}$
H74
D156
WAT1
B
SOD3
H27
H161
H75
$Mn^{2+}$
WAT1
D157
B
A
SOD5
H162
H27
H74
$Mn^{2+}$
WAT1
D158
B
A
SOD8
H27
H161
H75
$Mn^{2+}$
WAT1
D157
B
A
SOD9
H27
H161
$Mn^{2+}$
H74
WAT1
D157
B
A
(B)
kDa
Lysate supernatant
Lysate pellet
180 →
130 →
100 →
70 →
55 →
40 →
35 →
25 →
15 →
SOD1
SOD2
SOD3
SOD5
SOD8
SOD9
Control
Marker
SOD1
SOD2
SOD3
SOD5
SOD8
SOD9
Control
(D)
kDa
Control
MiniSOD9
245 →
180 →
140 →
100 →
75 →
65 →
45 →
35 →
25 →
20 →
15 →
10 →
Marker
50 mM
200 mM
300 mM
Marker
Lysate supernatant
300 mM
(C)
The C-terminal ligand pair is retained; both N-terminal His ligands are not
both ligand columns empty in all
spacing = 4 in all 11
Asp-x-x-x-His
SOD1 S A E T L E Y H Y G K H H Q A Y V N A A Q V W N H T F Y W S S M A P A L V T I D V W E H A Y Y I D Y R
SOD2 S A E T F E Y H Y G K H H K A Y V Q A A Q V W N H T L Y W N S M A P A V L T C D V W E H A Y Y I D Y R
SOD3 S E E T L D Y H Y G K H H Q T Y V N A A Q V W N H T F F W N G M K P A L L T I D V W E H A Y Y I D H R
SOD5 S R E T L E Y H H G K H H A T Y V Q A A Q V W N H S F Y W N S L S P P V L T C D V W E H A Y Y I D Y R
SOD8 S E E T L K Y H Y G K H H Q A Y V N A A Q N W N H T F Y W H S M S P P L L T C D V W E H A Y Y I D T R
SOD9 S Q E T L E F H H G K H H N T Y V N A A Q T W N H T F Y W S C M K P A L L T C D V W E H A Y Y I D Y R
MiniSOD4 – – – – – – – – – – – – – – – – – – – – – – – – – – – – – – – – S P P L L G N D V W E H A Y Y L K Y Q
MiniSOD9 – – – – – – – – – – – – – – – – – – – – – – – – – – – – – – – – – – P I L G V D V W E H S Y Y I D Y R
MiniSOD27 – – – – – – – – – – – – – – – – – – – – – – – – – – – – – – – – – – P I I G I D V W E H A Y Y L K Y Q
MiniSOD33 – – – – – – – – – – – – – – – – – – – – – – – – – – – – – – – – – – P I I G L D V W E H A Y Y L K Y Q
MiniSOD46 – – – – – – – – – – – – – – – – – – – – – – – – – – – – – – – – – – P L M G N D V W E H A Y Y L K Y Q
20 36 67 83 151 167
residue number in SOD1

**Figure S8. Recombinant SOD expression and predicted structures of full-length SOD, related to Figure 4. (A)** AlphaFold3 models of the six full-length MnSODs. Models were generated assuming a metal-bound homodimer. Structures are shown as cartoons, with the two subunits colored separately and the modeled active-site metal ion shown as a sphere. **(B)** SDS-PAGE analysis of recombinant SODs expression in *E. coli* carrying the corresponding pET-22b(+) construct. *E. coli* carrying the empty pET-22b vector served as the negative control. Lanes to the left and right of the molecular-weight marker (M) contain the soluble fraction (supernatant after cell lysis and clarification) and insoluble fraction (pellet), respectively. **(C)** The six full-length SODs and five MiniSODs were aligned using MAFFT (v7.407). The pentapeptide Asp-Val-Trp-Glu-His is invariant across all 11 sequences. Protein names and sequences are listed in Table S3. **(D)** SDS-PAGE analysis of recombinant MiniSOD9 expression in *E. coli*.

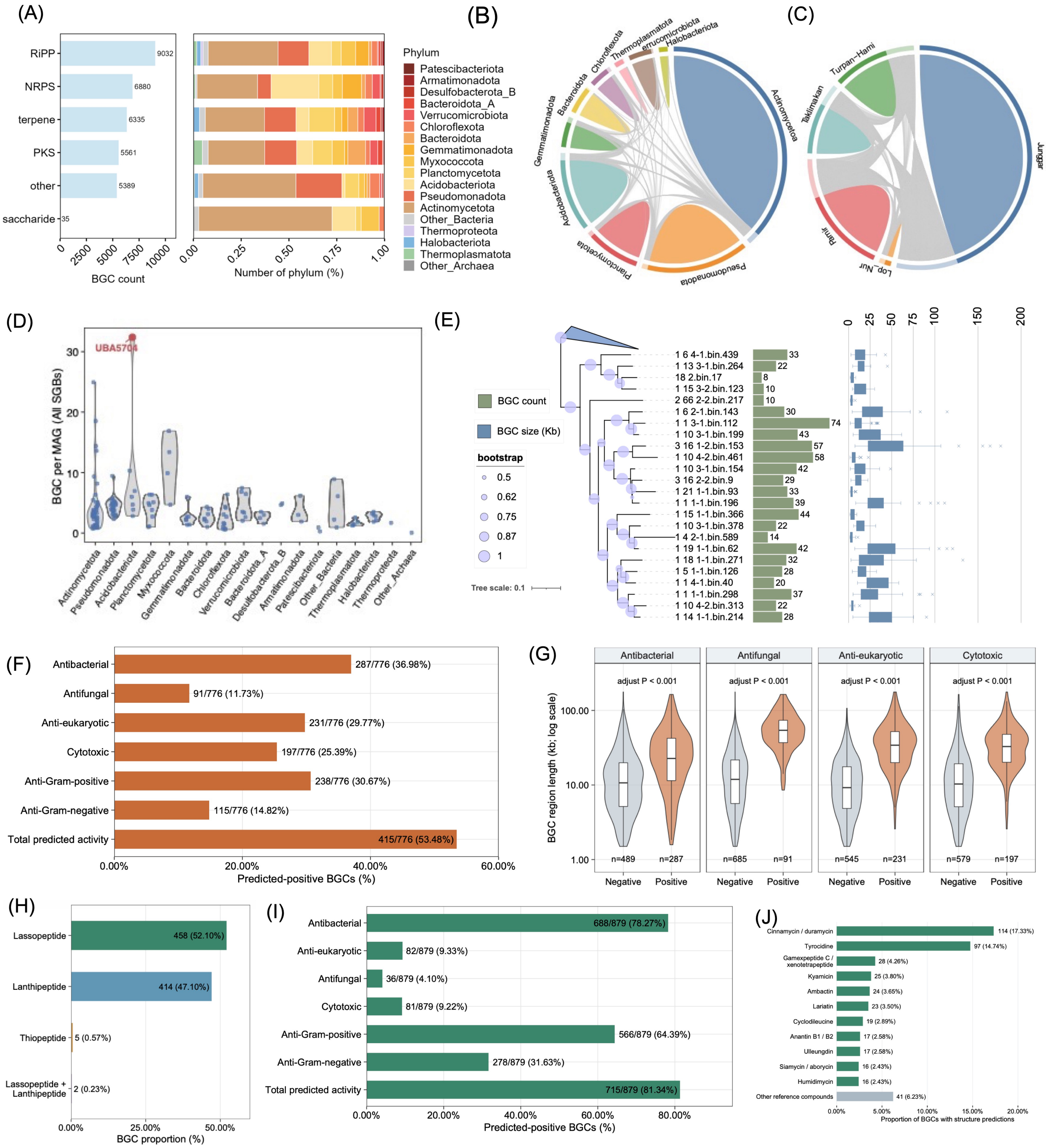


**Figure S9. BGC diversity, distributions and potential bioactivity prediction, related to Figure 5.** **(A)** Phylum composition of each BGC class. Left bars show BGC count in that class, right stacked bars show the percentage of BGCs contributed by each phylum within a class. **(B)** Sharing of GCFs among the ten phyla contributing the most GCFs. Colored sectors represent phyla, with widths proportional to their total GCF counts. Gray ribbons connect phyla that share GCFs, with widths proportional to the number shared by each pair. **(C)** Sharing of GCFs among regions. Colored sectors represent regions, with widths proportional to the number of detected GCFs. Gray ribbons connect regions sharing GCFs, with widths proportional to the number shared by each pair. **(D)** Family-level variation in BGC content across phyla. Violin plots show the distribution of mean BGC counts per MAG among families within each phylum. Each point represents one family, with means calculated across all SGBs, including those without detected BGCs. Family UBA5704 is highlighted in red. (**E**) Phylogenetic relationships and BGC content of UBA5704 SGBs. **(F)** Predicted bioactivities of 776 BGCs from UBA5704 SGBs, total predicted activity denotes BGCs positive for at least one category. **(G)** Length distributions of UBA5704 BGCs classified as positive or negative for each predicted bioactivity. **(H)** Class composition of the 879 BGCs selected for RiPP core-peptide analysis. **(I)** Predicted bioactivities of the 879 selected RiPP BGCs. **(J)** Reference-compound similarities predicted by DeepSeMS for RiPP BGCs.
